# The *Drosophila* corticotrophin releasing hormone ortholog Dh44 directly regulates fecundity via ovarian terminal filaments and corpora lutea

**DOI:** 10.64898/2026.12.16.772991

**Authors:** Bhawana Maurya, Jui-Ko Chang, Allan C Spradling

## Abstract

In vertebrates the hypothalamic-pituitary-gonadal (HPG) axis and related axes produce hormones that maintain organismal homeostasis. *Drosophila* display similarities to mammalian neuroendocrine anatomy and express multiple HP axis orthologs, but whether neuroendocrine factors directly control female reproduction remains unclear. Dh44, the vertebrate corticotrophin releasing hormone (CRH) ortholog, is produced in the hypothalamus-like pars intercerebralis region of the *Drosophila* brain and the midgut. We show Dh44 signaling is required for normal female fecundity. Dh44-R2 is expressed in the terminal filaments, structures that import molecules at the anterior of *Drosophila* ovarioles, and in corpus luteum (CL) cells at the ovariole posterior. Altering Dh44 reception in either location reduces egg laying, in some cases by changing the number of active ovarioles. We characterize gene expression that supports a role in ecdysteroid production for the CL, which develops from follicle cells after each ovulation. We propose that normal follicular occupancy of each ovariole is independently maintained by neural signals that control ovulation and TF-mediated signals that control GSC activity and cyst development. These signals are coordinated by an HPG-related neuroendocrine system that has been significantly conserved in diverse animals, including mammals.

## INTRODUCTION

The sequential organization of follicle development within the *Drosophila* ovary’s ∼16 ovarioles is one of its most striking anatomical features (King, 1970; Mahowald and Kambysellis, 1968; Fu and Spradling, 2026). Each ovariole (Figure 1A) begins with a germarium region containing 2-3 germline stem cells (GSCs), followed by a string of ∼7 sequentially older follicles. The germarium starts with a terminal filament (TF) that imports lipophilic molecules via LpR2, Oatp30B and potentially other transporters into the adjacent GSC niche (Figure 1B; Maurya and Spradling, 2026; Slaidina et al. 2021). GSC activity generates one new 16-cell germline cysts every 8-12 hours under favorable conditions (Drummond-Barbosa, 2019), whose ordered posterior movement through the germarium takes each cyst past two follicle stem cells (FSC) which each donate one epithelial founder cell. When the founders have proliferated sufficiently to cover the cyst’s 15 nurse cells and single oocyte with an epithelial monolayer, the new follicle buds from the germarium and joins the follicular assembly line.

**Figure 1:**
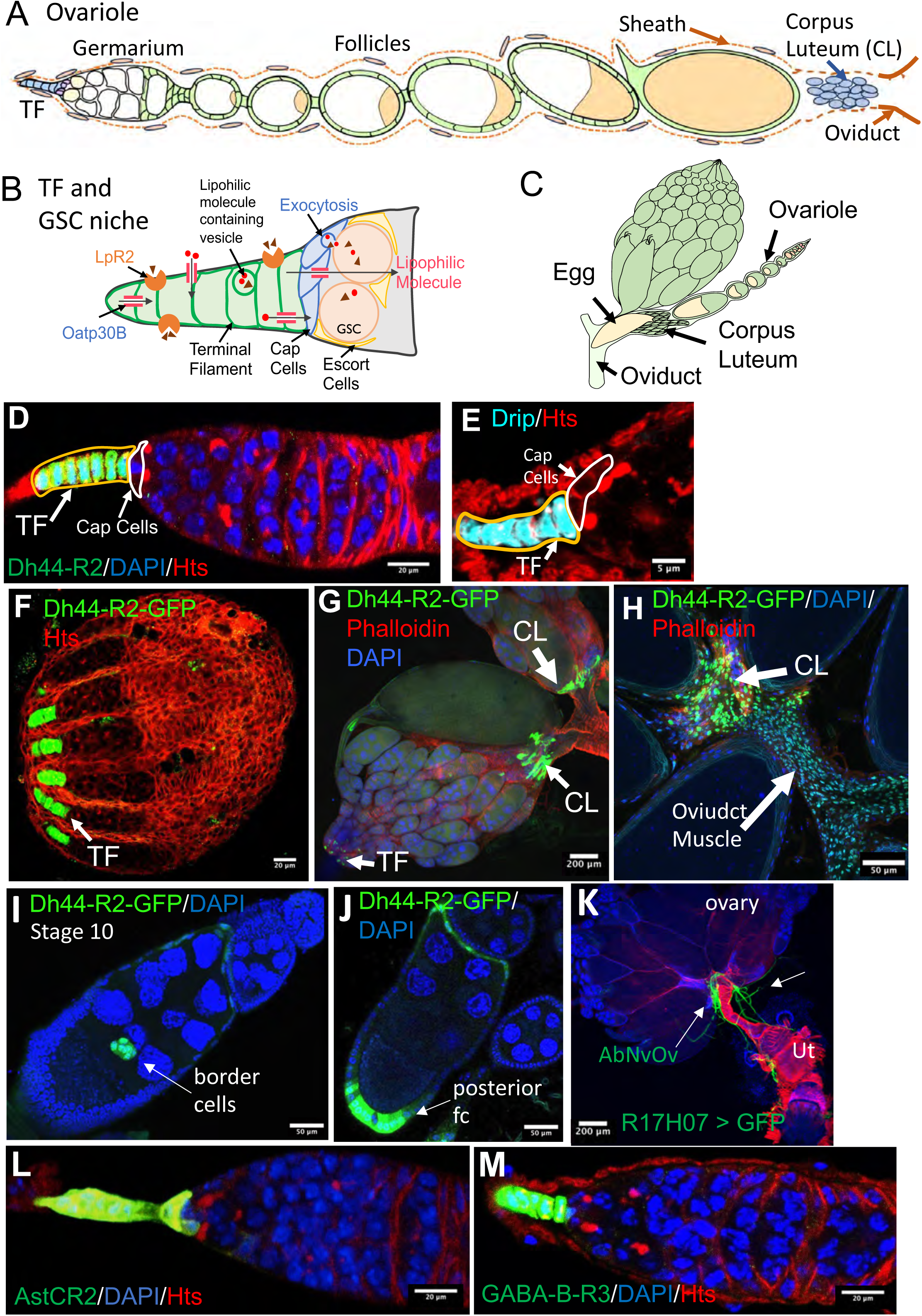
Ovariole structure and neuroendocrine receptor gene expression. **(A)** Schematic representation of a *Drosophila* ovariole surrounded by its epithelial sheath. The terminal filament (TF), a molecular importer, begins the anterior end of the germarium, where stem cells found new germline cysts and follicles. Completed follicles bud from the germarium to join a chain of 6-7 sequentially older follicles. Individual follicles occupy successively more posterior positions in the chain with each follicle addition by budding and loss by ovulation. Following ovulation, residual follicle cells develop into a corpus luteum in the space at the base of the ovariole before it joins the oviduct. **(B)** The TF imports lipophilic molecules (red circles and brown triangles) from the hemolymph via the LpR2 receptor and the Oatp30B transporter. Imported molecules are packaged into vesicles, move through the TF and enter cap cells (blue) by transcytosis, and enter germline stem cells (GSCs) or their surrounding escort cells. **(C)** An ovary showing its ovarioles. At ovulation, the oocyte/egg enters the oviduct, while its follicle cells remain in the ovariole sheath and develop as a corpus luteum (CL). **(D)** *Dh44-R2-T2A-GAL4>UAS-nls:GFP*. reporter expression in TF cells. Note expression in TF cells (yellow outline), but not cap cells (white outline). **(E)** Expression of the aquaporin channel Drip (green) is enriched in terminal filament cells and absent from cap cells. **(F)** Pupal ovary showing Dh44-R2 reporter in TFs. **(G-I)** Dh44-R2 reporter also expresses in CLs (G-H), oviduct muscle (H), border follicle cells (I), and posterior follicle cells (J). **(K)** Dh44-R2 enhancer construct R17H07 expresses in abdominal oviduct nerves (AbNvOv). **(L)** AstC-R2 reporter expression in TF and cap cells (line GMR11A12). **(M)** GABA-B-R3 reporter expresses in TF (*GABA-B-R3-T2A-GAL4>UAS-nls-GFP*). GFP, green; DAPI, blue; Hts or phalloidin, red. Scale bars D, 20 μm; E, 5μm; F, 20 μm; G, 200 μm; H-J, 50μm; K, 200 μm; L-M, 20 μm. Ut =uterus.

After developing through 14 recognized stages, the mature S14 oocyte is released at ovulation by Mmp2 digestion of a small patch of posterior follicle cells, identifiable earlier by specific gene expression (Figure 1J). The remaining follicular cells form a corpus luteum (CL) that develops a yellowish color with age (Figure 1A, C; Deady et al. 2015; Knapp and Sun, 2019; Jevitt et al. 2020; review Berg et al. 2024). The cellular development, gene expression, and function of the *Drosophila* CL remain little understood, however. In particular, whether the fly CL resembles the mammalian corpus luteum which is signaled by estrogen and luteinizing hormone (LH) to develop into a structure that produces high levels of a steroid hormone (Stocco et al. 2007; Stouffer et al. 2013; Tariq et al. 2026) *Drosophila* has a strong ortholog of the LH, FSH and TSH receptors, Lgr1 (Nishi et al. 2000) that is known to function as a GPCR that signals through cAMP (Sudo et al. 2005). Lgr1 can be activated by the conserved heteromeric ligand Gpb5/GPa2 (Sudo et al. 2005) both of which are orthologous to human genes that function as Thyrostimulin. Gpb5 is expressed in the CC (Zhu et al 2024), and in a small cluster of cells in the ventral nerve cord (Perkins et al. 2015; Jia et al. 2018). Lgr1 most closely resembles the LH receptor Lhcgr, and is also expressed in the CC (Zhu et al 2024), but it remains unclear if it functions like LH in vivo.

Follicle production, maturation, and ovulation are tightly regulated within each ovariole in harmony with multiple organs and sensory inputs by a complex neuroendocrine system (de Velasco et al. 2007). Nutrient availability in the diet as relayed by insulin and ecdysone levels represents a major regulator of egg production (Drummond-Barbosa and Spradling, 2001; LaFever and Drummond-Barbosa, 2005; Terashima et al. 2005; Nässel et al 2013; Drummond-Barbosa, 2019). In response, the proliferation and growth of ovariolar components are coordinately modulated such that the germarium, and follicular architecture scarcely change over a fourfold range of egg production. Many pathways and regulatory molecules are involved in this robust, homeostatic control, including the steroid hormone ecdysone (Buszczak et al. 1999; Knapp and Sun, 2017), the sesquiterpenoid juvenile hormone (JH) (Gruntenko et al 2010; Eswaren et al. 2022; Oh et al. 2019; Zhang et al. 2021; Zhu et al. 2024), multiple enteroendocrine and neural peptides (Nässel and Zandawala, 2020; Zhu et al. 2024; Sadanandappa et al. 2026), as well octopaminergic signaling that controls ovulation (Deady and Sun, 2015; Berg et al. 2024). Previous studies postulated that the *Drosophila* CL remodels to secrete ecdysone (Deady et al. 2015), much like the mammalian CL transforms in as little as 2 hours to produce large amounts of progesterone during the post-ovulatory menstrual cycle phase or to sustain pregnancy (Stocco et al. 2007; Stouffer et al. 2013).

Activated primordial follicles in vertebrate ovaries are regulated by a homeostatic system involving multiple neuroendocrine axes including the hypothalamic-pituitary-adrenal (HPA), hypothalamic-pituitary-gonadal (HPG), and others (Charmandari et al. 2005; Kaprara and Huhtaniemi, 2018; Hill and Elias, 2018). Comparative evolutionary studies suggest that many animal groups including invertebrates contain a similar system (Scharrer and Scharrer, 1944; Scharrer, 1987; Hartenstein, 2006; Dong et al. 2013; Nässel and Zandawala, 2020; Koyama et al. 2025) that controls physiological homeostasis as well as reproduction. For example, the *Drosophila* brain contains the pars intercerebralis (PI), a hypothalamus-like region (Scharrer and Scharrer, 1944; de Velasco et al., 2007; Nässel et al. 2013), whose neurons are connected to the corpus cardiacum (CC), which resembles the pituitary (de Velasco et al., 2007; Hughson et al. 2021; Hückesfeld et al., 2021). The CC further connects to the JH-producing corpus allatum (CA), the neurosecretory cell-rich hypocerebral ganglion (HCG) (King et al. 1966), and in larvae to the ecdysone producing prothoracic gland (PG). scRNAseq studies and complete connectomic mapping of the larval brain further support the view that the Drosophila and vertebrate neuroendocrine systems are evolutionary relatives (Hartenstein, 2006; Hückesfeld et al., 2021; Corrales et al. 2022).

High resolution scRNAseq analysis of the adult CC, CA, and HCG identified hundreds of genes in each tissue that include hormone pathway genes for AKH, and JH production, a full circadian regulatory circuit (in the CA), and many neuroendocrine ligands and receptors (Zhu et al. 2024). The connectome of the adult *Drosophila* nervous system now provides the foundation for mapping neuroendocrine axes and their secretory cells at subcellular resolution (Berg et al. 2026; McKim et al. 2026; Tastekin et al. 2026).

However, the functional roles played by the *Drosophila* neuroendocrine axes in female gametogenesis remain uncertain, beyond producing hormones and neuropeptides to which the ovary and many other tissues respond indirectly. Gene expression studies show that the adult CC synthesizes AKH (the Drosophila gonadotrophin ortholog; Staubli et al. 2002; Zandawala et al. 2018; Hughson et al. 2021), Proc, sNPF, Gpb5 and Dh31 neuropeptides (Zhu et al. 2024), consistent with its pituitary-like role. Neurons and neurosecretory cells in the PI produce insulin-like peptides, and a corticotrophin releasing hormone (CRH)-like signal termed Diuretic hormone 44 (Dh44) (Lovejoy and Jahan, 2006; Cabrero et al., 2002; de Velasco et al. 2007). Genes of the CRH pathway are expressed in the human ovary (Asakura et al. 1997). Dh44 expression was also detected by RNAseq in two different *Drosophila* midgut regions (Marianes and Spradling, 2013; Buchon et al. 2013). Dh44 signaling plays a major role in controlling physiology (McKim et al. 2026), stress responses (Cannell et al. 2016; Dus et al. 2015; Johnson and White, 2009) and circadian responses (Barber et al. 2021; Poe et al. 2024; Chong et al. 2025). Dh44 signals through two distinct G protein-coupled receptors, DH44-R1 and DH44-R2, whose mammalian counterparts are corticotropin-releasing hormone receptors CRHR2 and CRHR1 (Johnson et al., 2004; Hector et al., 2009). Dh44-R1 is predominantly expressed in PI neurons where it mediates central, behavior-related functions such as nutrient/sugar sensing and relaying circadian information (Dus et al. 2015). Dh44-R2, by contrast, is the principal receptor expressed in the Malpighian tubules, the major insect renal organ where it mediates a diuretic response to circulating Dh44, driving fluid and ion secretion (Cannell et al. 2016). However, the response to osmotic and ionic stress is complex and involves other factors in addition to Dh44 (Zandawalla et al. 2021). CG15537 is orthologous to CRH-BP, whose binding to CRH inhibits signaling. In monkeys, CRH and CRH-BP are expressed and postulated to directly function during the growth and regression of the corpus luteum (Xu et al. 2006; Xu et al. 2007).

Here we show that Dh44, the *Drosophila* ortholog of corticotrophin releasing hormone, acts directly on ovarioles by binding to Dh44-R2 in terminal filaments and corpora lutei to regulate follicle development. We characterize CL gene expression in depth and show that following ovulation, corpora lutea express genes reminiscent of the mammalian luteinization program that lead to ecdysteroid gene expression and regression. When Dh44 signaling is disrupted, cysts production, follicle number regulation in ovarioles and CL size is altered, and varies between ovarioles. We propose that Dh44 mediates interactions between the TF and CL that control ovariole function and maintain the number of follicles at a constant level. Our findings provide evidence that *Drosophila* egg production is regulated by multiple hypothalamic-pituitary-gland axes expressing neuroendocrine genes that have been conserved from insects to mammals.

## RESULTS

### The terminal filament expresses neuroendocrine and neurotransmitter receptors

To look for candidate direct regulators of *Drosophila* ovarian function we screened existing reporter gene libraries (Karpen and Spradling, 1992; Janett et al., 2012; Nagakar-Jaiaswal et al. 2015) and scRNAseq data (Jevitt et al. 2020; Slaidina et al. 2020; Slaidina et al. 2021) for evidence that candidate neuropeptide receptors are expressed in the TF (Figure 1D, L, M; Table 1). Dh44-R2, a receptor for the *Drosophila* corticotrophin releasing hormone ortholog Dh44, was of particular interest. Reporter lines including PZ00275, and *Dh44-R2-T2A-GAL4* specifically expressed in TF cells (Figure 1D) but not in the cap cells. Dh44-R2 is present in TFs during pupal development (Figure 1F) and in adult ovarioles (Figure S2A). Strong and TF-specific expression was validated in pupal ovaries by scRNAseq (Slaidina et al. 2020), however, Dh44-R2 mRNA in adult TF cells was below detection (Slaidina et al. 2021). In addition, we observed Dh44-R2 expression where posterior ovarioles join the oviduct, known as the calyx region (Figure 1G). Calyx expression corresponded mostly to the corpus luteum cells of each ovariole, collectively “corpora lutea” (Figure 1H; Figure S2B). In addition, the Dh44-R2 reporter expressed in stage 10 border follicle cells (Figure 1I), posterior follicle cells (Figure 1J), and weakly in oviduct muscle (Figure 1H). A Dh44-R2 GAL4 reporter drove expression in the posterior nerves that enervate individual ovarioles in the calyx (Figure 1K).

**TABLE 1.**
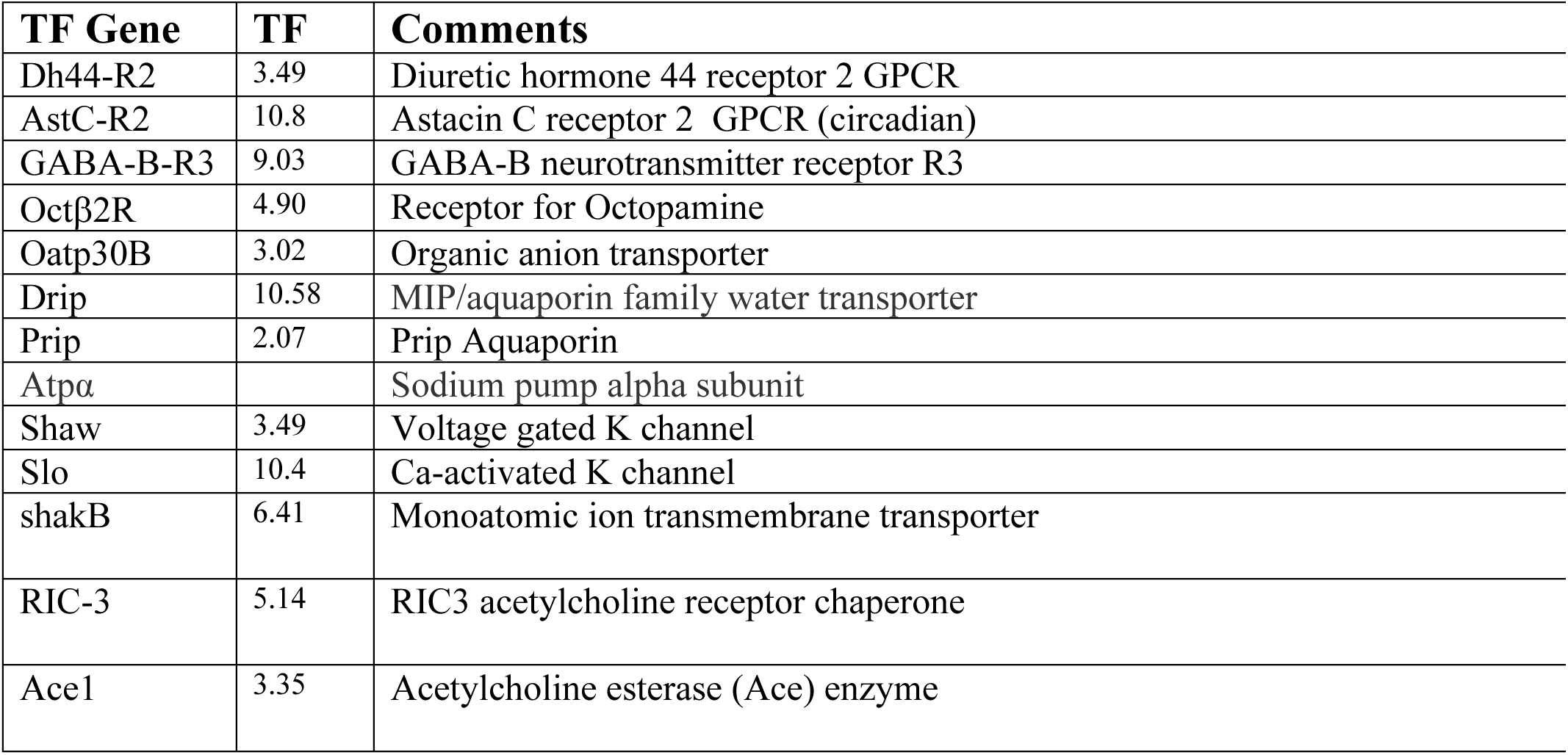
Terminal Filament Neuroendocrine Genes. Table summarizing the expression and putative function of receptors and ion channels specific to the terminal filament/cap cell cluster, based on screens of strain libraries containing reporter constructs (Karpen and Spradling, 1992; Janett et al., 2012) and ovary single-cell RNA-seq data (Slaidina et al. 2021).

Allatostatin C receptor 2 (AstC-R2), an ortholog of human somatostatin receptor 2 senses nutrient stress in the gut and communicates with the CC to increase Akh production (Kubrak et al., 2022). AstC is required for circadian regulation of ovarian behavior (Zhang et al., 2021). Using a reporter, we found that AstC-R2 is also expressed in the terminal filament (Figure 1L), which was validated by scRNAseq. We further observed reporter expression in the TF of GABA-B-R3, the metabotropic GABA-B receptor subtype 3 for neurotransmitter GABA (Figure 1M), scRNAseq data supports this. The GABAB-R3 receptor, mediates GABA’s inhibitory input onto pacemaker s-LNv neurons and is required to sustain normal 24-hour circadian periods (Dahdal et al. 2010; Watanabe et al 2014).

### Brain-derived neuropeptide Dh44 regulates egg production

The test whether terminal filament-mediated expression of Dh44 signaling modulates egg laying and overall fecundity, we first globally knocked down *Dh44*. Dh44 is expressed in neurosecretory cells of the PI region of the brain and midgut (Figure 2A). Knockdown of *Dh44* using the ubiquitous *Actin-GAL4* driver eliminated Dh44 expression in the adult brain (Figure 2B) and significantly reduced egg laying (Figure S2C). Knocking down Dh44 with the neuron-specific driver *elav-GAL4* produced a similar reduction in egg production with each of three *Dh44* RNAi constructs (Figure S2D). We also generated two CRISPR presumptive null alleles of *Dh44* (Figure S1A; Methods) and observed after a 4-5day lag that egg production was stably reduced (Figure 2C,D). A surprising feature of the KD ovaries was that ovarioles behaved differently (Figure 2C, dashed regions). Comparison of wild type, *Dh44* null heterozygotes, *Dh44* null homozygotes, and *Dh44 null/Dh44* deletion (Figure 2E) showed that the CRISPR mutants acted genetically like null alleles. The results indicate that *Dh44* is required to promote egg production, but its full mechanism of action remained unclear (Figure 2F).

**Figure 2:**
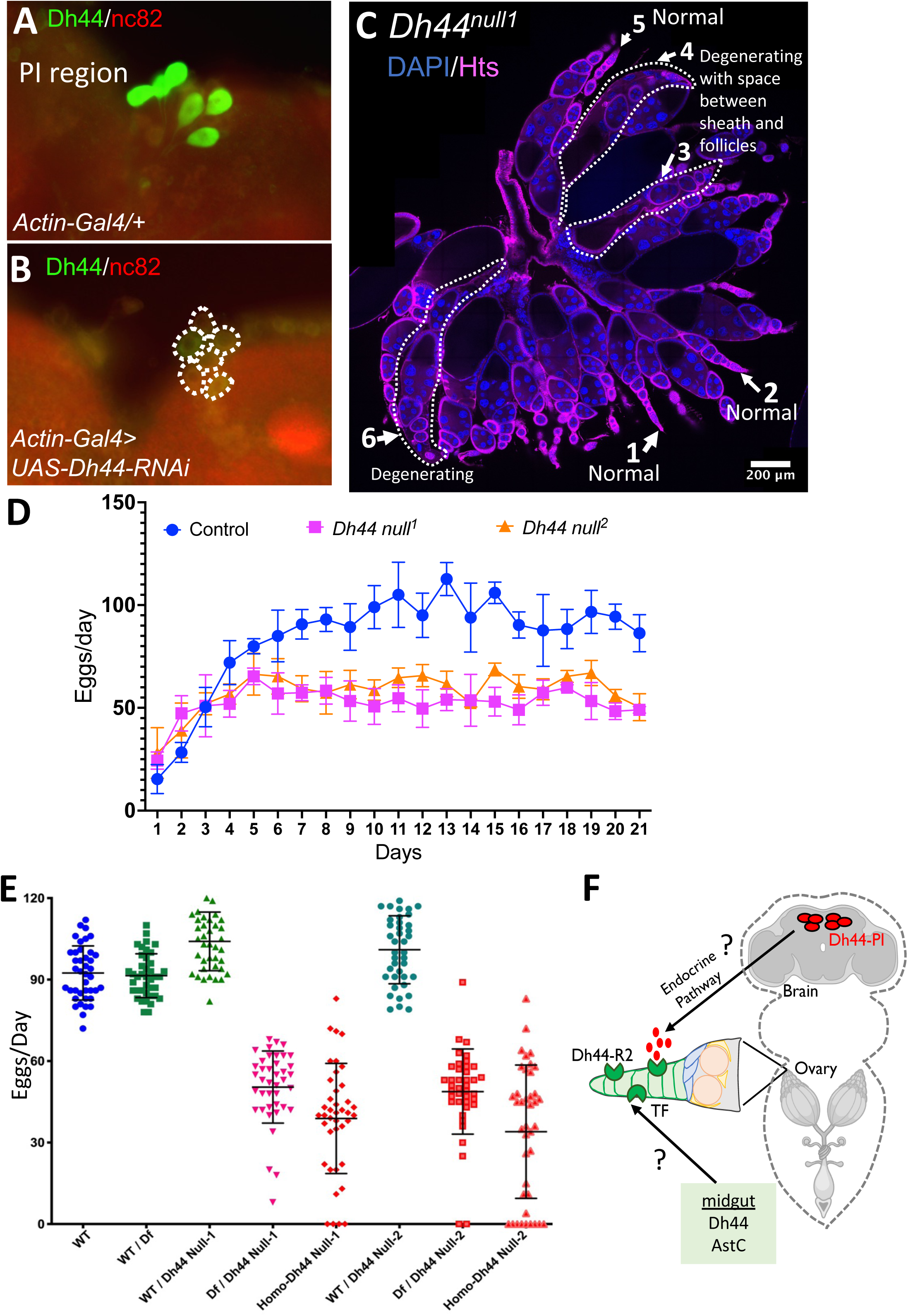
Dh44 is required for normal egg production. **(A)** Six Dh44-reporter expressing neurons in the pars intercerebralis (PI) of a control female adult (*Actin-GAL4/+*) or **(B)** in corresponding cells (dotted outline) of a *Dh44* KD female (*elav-GAL4>Dh44-RNAi*). GFP, green; nc82 (anti-Bruchpilot) marking neuropil, red. (C) Ovary from *Dh44^null1^* CRISPR mutant stained with DAPI (blue) to label nuclei and Hts (magenta) to label follicle cell membranes and fusomes. Numbers mark individual ovarioles. Ovarioles 1, 2, and 5 appear normal, with follicles of progressing size enclosed within an intact sheath. Ovariole 3 ,4 and 6 (white dotted outline) is degenerating, with a visible space between the sheath and developing follicles. **(D)** Eggs laid per day over 21 days by control, *Dh44^1^*, and *Dh44^2^* CRISPR mutants. All data are mean ± SEM, N = 21 independent experiments (each with 3 replicates per genotype). **(E)** Eggs laid per day during 6 to 9 by females of 8 genotypes (x axis), see text. Df = a strain with a deletion of the Dh44 locus. Data from N>30 individual females. **(F)** Model of Dh44 signaling from the PI region to the ovary via the hemolymph.

### Dh44-R2 mediated signaling in the terminal filament influences reproductive output

We used the highly TF-selective *bab1-GAL4* driver (Maurya and Spradling, 2026), a temperature-sensitive *GAL80^ts^* repressor, and 4 different *Dh44-R2-RNAi* lines to investigate the requirement Dh44-R2 in the TF. After a 2 day lag following temperature shift to initiate knockdown, egg-laying capacity decreased in all four lines and a lower, line-specific egg-laying level was then stably maintained at least until day 16 corresponding to about 75% (line 1,2), 60% (line 3), or 40% (line 4) of control (Figure 3A).

**Figure 3:**
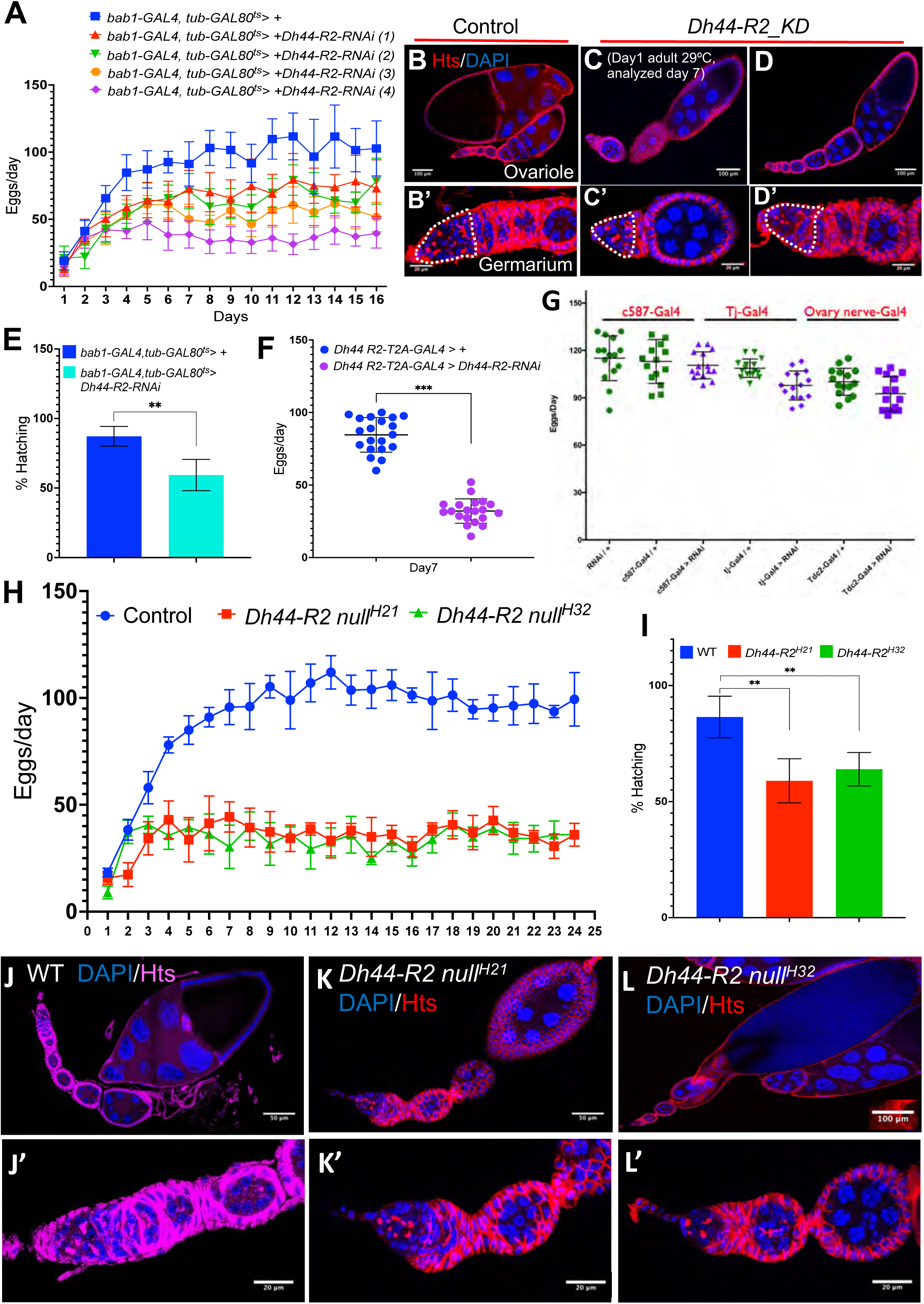
Dh44-R2 knockdown in the terminal filament reduces egg laying and causes cyst defects. **(A)** Eggs laid per female per day following shift from 18°C to 29 °C on day 0 to initiate adult-specific knockdown of *Dh44-R2* in TFs using *bab1-GAL4, GAL80^ts^*, and four *Dh44-R2* RNAi lines (*1-4*). Egg laying was reduced relative to control (blue) for each line. All data are mean ± SEM; N = 16 independent experiments (each with 3 replicates) per genotype. **(B)** Control ovariole (*bab1-GAL4, tub-GAL80ts>+*) from female at day 7 showing developing follicles. **(B′)** Magnified view of the germarium from the ovariole in B, showing cyst progression in regions 1 and 2a (dotted lines). **(C)** Ovariole from conditional TF-specific KD (*bab1-GAL4, tub-GAL80ts>Dh44-R2-RNAi (4)*, analyzed as in B. Note small germarium, reduced follicle number and follicle defects. **(C′)** Magnified view of germarium in C, showing reduced region 2a, and absent region 2b. Scale bars, 20 μm (B’, C’); Scale bar, 100 μm (B, C). **(D)** A different ovariole from conditional TF specific Dh44-R2 knockdown as in C, but with morphology comparable to the control (B). **(D’)** Magnified view of the germarium in D (dotted outline) showing normal cyst progression as in (B′). **(E)** Hatching rate (%) of eggs laid by control and *Dh44-R2 KD* females. N = 16 experiments. Unpaired two-tailed t-test with Welch’s correction, ** p< 0.01. **(F)** Eggs laid on day7 for control (*Dh44-R2-T2A-GAL4*) and *Dh44-R2* knockdown females (*Dh44-R2-T2A-GAL4* >*Dh44-R2 RNAi*) driven by the Dh44-R2-TA promoter GAL4 construct. 20 independent experiments per genotype- blue and purple points (each with 3 replicates). Unpaired two-tailed t-test with Welch’s correction, ***P < 0.001. **(G)** Eggs laid per day following *Dh44-R2* knockdown using the somatic cell drivers *c587-GAL4*, *tj-GAL4*, and *Tdc2-GAL4*. None of the drivers reduced egg production significantly compared with control. N = 15 independent experiments per genotype. **(H)** Eggs laid per day by *Dh44-R2^H21^* and *Dh44-R2^H32^* null mutants (Figure S1B) compared with control. N =12 independent experiments per genotype (each with 3 replicates). **(I)** Hatching rate of eggs laid by WT, *Dh44-R2^H21^*, and *Dh44-R2^H32^*, showing reduced hatching in both mutants. Results were pooled from the 24 days of experiment in I (each with 3 replicates) per genotype, Unpaired two-tailed t-test with Welch’s correction, **P < 0.001. **(J, J′)** Control ovariole (J) and germarium (J′). **(K, L)** Ovarioles from *Dh44-R2^H21^* (K) and *Dh44-R2^H32^* (L) mutants, showing fewer early-stage follicles than control. **(K′, L′)** Germarium from *Dh44-R2^H21^* (K′) and *Dh44-R2^H32^* (L′) mutants, showing retention of a few GSCs and forming cysts, with complete loss of region 2a and most 2b cysts. Some wild type appearing ovarioles are not shown.

To investigate the cellular basis of reduced egg production, we examined germline cyst and follicle development in *Dh44-R2* line 4 knockdown ovaries at day 7 (Figure 3B-D). *Dh44-R2* knockdown reduced early-stage follicles (stages 1–8) in a subset of ovarioles (Figure 3C), whereas other ovarioles (Figure 3D) resembled controls (Figure 3B). Closer examination of affected ovarioles showed that their germaria were greatly reduced in size and contained fewer 8-cell and 16-cell germline cysts (Figure C’, D’) relative to control germaria (Figure 3B’). KD ovarioles that appeared normal did not show these changes (Figure 3D’ vs 3B’). The percentage of eggs that hatched when the eggs came from Dh44-R2 line 4 knockdown mothers was reduced to 55% compared to nearly 90% in controls (Figure 3E). We tested the effects of other GAL4 drivers, and found that using a Dh44-R2-T2A promoter construct to drive Gal4 RNAi line 4 in a *Dh44-R2*-generated pattern lowered egg laying to about 40% of control, the same as *bab1-Gal4*. In contrast, driving Dh44-R2 RNAi driven by a series of somatic cell drivers including *c587-GAL4* or *Tj-GAL4* (expressed cap and escort cells), and *Tdc2-GAL4* (expressed in tyraminergic / octopaminergic neurons that innervate the ovaries and oviducts), did not significantly reduce egg laying compared to controls (Figure 3G) or alter ovariole morphology. Only removal of Dh44 function in the TF, where it is expressed, caused significant changes.

We generated two CRISPR-mediated null alleles of *Dh44-R2* (Figure S1B, Methods). Both null lines exhibited a stable reduction in egg-laying capacity to about 40% of controls (Figure 3H). Both null mutants also reduced hatching to just 60-65% of eggs (Figure 3I), similar to strong *Dh44-R2* KD. The concordance between the two independently generated null alleles and TF-targeted RNAi shows that the reduced egg laying was due to the loss of Dh44-R2 function in *bab1*-expressing cells, and not in other Drosophila tissues. The null alleles also showed changes in cyst and follicle occupancy of the germarium, with many fewer 8 and 16-cell cysts (Figure 3J-L), like *Dh44-R2* KD.

### TF-expressed Drip and GABA-B-R3 genes are also required for normal fecundity

To investigate whether other TF-expressed genes (Figure 1E, M) affect fecundity, we knocked down the Drip water channel using the same approach (Figure S3A-B). With two different RNAi lines, egg laying was reduced about 50% (Figure S3C). Water uptake by aquaporins such as Drip and Prip are known to function in hydration during insect egg maturation (Mahowald et al. 1983; Maruyama et al. 2015; York-Andersen et al. 2021).

Knockdown of *GABA-B-R3* in the TF similarly reduced egg laying by ∼25% compared with controls (Figure S3D). *GABA-B-R3* knockdown ovaries also showed defects in germline cyst differentiation (Figure S3E).

### Deep sequencing of corpus luteum gene expression

Since Dh44-R2 expression in the ovary was mainly located in the TF and CL cells (Figure 1D,F-H; Figure S2B), we wondered if some of the effects of Dh44-R2 disruption were because the interactions between these two regions was affected. We examined the basal CL cells in an ovariole at multiple times after eclosion and found that follicles can be removed from the calyx while leaving the CL-containing region intact (Figure 4A). Reproductive tracts from day 1 females had no visible CLs (Figure 4A, day 1), while in early CLs about 1 follicle’s worth of CL cells were visible per ovariole (Figure 4A, day 6), but 2-3 times that amount had arisen by day 15 (Figure 4A, day 15). Since about 2-3 eggs per ovariole per day were laid (Figure 3H), nearly all early follicles must persist as a CL only until the next ovulation, or about 8-12 hours under the well fed conditions used.

**Figure 4:**
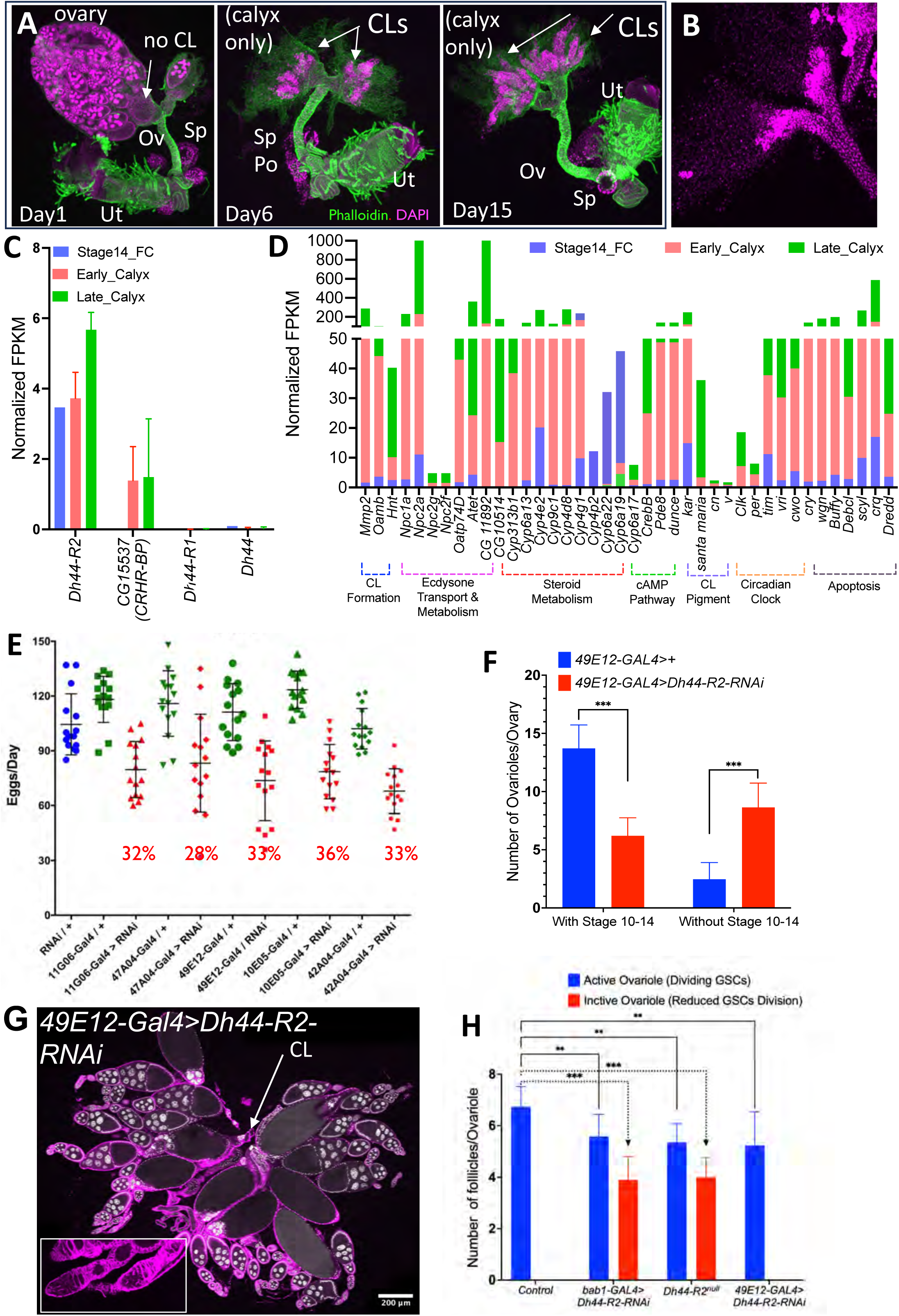
Corpus luteum formation, gene expression and the role of Dh44. **(A)** Corpus luteum (CL) are absent on 1 day after eclosion, but CL cells are present in each ovariole on day 6; CL cells increase further by day 15. F-actin (phalloidin), green; nuclei (DNA), purple. Ov, ovary; Sp, spermatheca; Po, parovaria; Ut, uterus. B. CL cells in calyx regions isolated by dissection; day 4, day 14, and RNA used for RNAseq (Methods). **(C)** Expression of *Dh44-R2*, *CG15537* (*CRH-BP*), *Dh44-R1*, and *Dh44* in stage 14 follicle cells (Stage14_FC, blue), early calyx (red), and late calyx (green), shown as normalized fragments per kilobase of transcript per million mapped reads (FPKM). *Dh44-R2* is expressed in all three samples and is highest in the late calyx. *CG15537* (*Dh44-BP*) is detected in the early and late calyx but not in stage 14 follicle cells. *Dh44-R1* and *Dh44* are at or near background in all samples. Bars show mean ± SD (n = 3 replicates). **(D)** Genes involved in CL formation, ecdysone transport and metabolism, steroid metabolism, cAMP signaling, CL pigment, circadian clock, and apoptosis in stage 14 follicle cells, early calyx, and late calyx. Most genes are enriched in the calyx samples relative to stage 14 follicle cells. **(E)** Number of eggs laid per day following *Dh44-R2* knockdown in late follicle cell/CL *GAL4* drivers (Deady et al. 2015) (*11G06-GAL4*, *47A04-GAL4*, *49E12-GAL4*, *10E05-GAL4*, and *42A04-GAL4*), compared with their respective *GAL4/+* and *Dh44-R2-RNAi/+* controls. All data are mean ± SEM. **(F)** Number of ovarioles per ovary with or without egg chambers at stage 10-14 in control (*49E12-GAL4>+*) and *49E12-GAL4>Dh44-R2-RNAi* knockout. N= 42 total number of ovarioles analyzed. **(G)** Ovary from *49E12-GAL4>Dh44-R2-RNAi* females. Boxed region showing germarium with differentiating cysts, fewer late-stage follicles from stage 10 onward, and abnormal late-stage egg chambers. Hts labels fusomes and cell membranes, DAPI marks nuclei. Scale bar, 200 μm. **(H)** Number of follicles per ovariole in control, *bab1-GAL4>Dh44-R2-RNAi*, *Dh44-R2^null^*, and *49E12-GAL4>Dh44-R2-RNAi*. Ovarioles were classified as active (dividing, GSCs; blue) or inactive (reduced GSC division; red). Knockdown in TF or loss of *Dh44-R2* reduced the number of follicles per ovariole relative to control, and a subset of ovarioles in *bab1-GAL4>Dh44-R2-RNAi* and *Dh44-R2^null^* females was inactive. While *Dh44-R2* knockdown in TFs reduces follicle number and produces inactive ovarioles with reduced GSC division, knockdown in late follicle cells/CL results in fewer follicles per ovariole without inactive ovarioles. N= 142 total number of ovarioles analyzed. Statistical significance was determined by unpaired two-tailed Student’s t-test (* p < 0.05, ** p < 0.01, *** p < 0.001).

RNAseq was carried out using dissected calyx tissue enriched in CL cells at three early times (4-5 days) and three late times (17-20 days) after eclosion. The major cellular contaminants were from oviduct and sheath tissue, which could not be removed further without releasing CL cells. Gene expression in sheath and oviduct has been characterized by scRNAseq (Jevitt et al. 2020), and strongly expressed genes in these tissues could not be measured in the CL (Drip, Pka-R2, Diap1). However, most genes of interest for understanding the CL were not detected at high levels in sheath or oviduct.

As in mammals, gene expression in *Drosophila* that ultimately leads to ovulation starts during follicle maturation. An ecdysone pulse essential for ovulation takes place between stage 9-10A, and the early gene ftz-f1, the ortholog of SF-1, is induced by S10B (Knapp and Sun, 2017; Knapp et al. 2019; Knapp et al. 2020; Oramas et al. 2023; Zeng et al. 2024; Table 2). We used previous gene expression studies using Affymetrix arrays of carefully staged follicles (Tootle et al. 2011), as well as RNAseq studies of stage 14 follicles with or without enzymatic removal of follicle cells (Greenblatt et al. 2019; Pang et al. 2023), to infer the transcriptional state before ovulation in S14 follicle cells that give rise to the CL (see Methods; Figure 4; Table S1). We discovered that enzymatic removal of follicle cells activates polyA addition on oocyte genes that are part of the oocyte to embryo transition (Benoit et al. 2005; Cui et al. 2013). The genes described by Cui et all (2013) have higher polyA-containing mRNA levels in defolliculated S14 follicles than in intact S14 follicles, and could not be used to measure follicle cell-specific expression for such genes. Most genes were unaffected, and measurements of expression in young and old CL cells was not affected.

**TABLE 2.** Gene expression by follicle stages. Table summarizing the gene expression of during late follicle stages in wild type and three indicated mutant strains. Data from Tootle et al. 2011.

| **Gene** | **S9-10A** | **S10B** | **S12** | **S14** | **S14 ftz-f1<sup>03644</sup>** | **S14 Hr39<sup>4433</sup>** | **S14 Cyp18a1** |
|---|---|---|---|---|---|---|---|
| Eip74EF | 32 | 450 | 140 | 20 | 22 | 16 | 120 |
| ftz-f1 | 432 | 1,010 | 450 | 432 | 220 | 478 | 431 |
| Eip75B | 625 | 112 | 360 | 340 | 224 | 338 | 263 |
| hnt | 105 | 21 | 5.6 | 120 | 84 | 25 | 22 |
| sim | 270 | 180 | 190 | 228 | 190 | 190 | 196 |
| tgo | 340 | 710 | 320 | 246 | 220 | 250 | 310 |
| Dh44-R2 | 50 | 37 | 56 | 34 | 6.4 | 45 | 35 |
| Dh44-BP | 2.7 | 1.7 | 3.5 | 3.8 | 2.7 | 4.5 | 3.3 |
| phtm | 6.1 | 8.9 | 13.5 | 12.5 | 4.5 | 6.4 | 11.2 |
| dib | 53.7 | 12.2 | 23.3 | 20.8 | 13.8 | 25.6 | 24.2 |
| shd | 34.7 | 15.7 | 17.3 | 32.0 | 27.0 | 33.1 | 20.7 |
| Oatp74D | 0.66 | 1.1 | 21 | 32 | 29 | 18 | 20 |
| Lgr1 | 19 | 15 | 14 | 16 | 25 | 21 | 27 |
| cPges | 5,100 | 2,700 | 4,600 | 5,100 | 5,000 | 6,100 | 5,000 |
| mPges2 | 480 | 470 | 580 | 580 | 570 | 480 | 530 |
| YP1 | 18,130 | 4,988 | 349 | 460 | 219 | 42.1 | 9,913 |
| YP2 | 18,950 | 5,640 | 235 | 678 | 182 | 131 | 8,772 |
| YP3 | 16,890 | 4,664 | 418 | 910 | 235 | 70 | 7,398 |

### The corpus luteum upregulates steroid and lipid-related genes

The *Drosophila* CL, by analog to the mammalian CL, was proposed to differentiate into a structure synthesizing the steroid hormone 20-hydroxyecdysone (20E), or a closely related ecdysteroid (Deady et al. 2015). Currently, gene expression in late stage follicles is much better characterized (reviewed in Berg et al. 2024) than changes after ovulation, hence little is known about whether developing Drosophila CL cells undergo significant remodeling analogous to luteinization. Perhaps because of the greater depth of RNAseq compared to scRNAseq, we identified hundreds of genes that changes significantly between S14 and early CL cells, as well as genes that changed between early and late corpus luteum (Table S1, Table S2).

Multiple genes associated with steroid hormone production changed significantly in during the production of the corpus luteum (Figure 4D; see also Table S1). These include, the Npc1a (>10X), Npc2a (>40X), genes that promote ecdysone synthesis, Start1, the Drosophila ortholog of Stard3, as well as the Atet gene used to load ecdysone into vesicles for excretion (Yamanaka et al. 2015). Atet is already substantially expressed in S14 follicle cells, sustains this level in the early CL and then increases more than tenfold further in late CL cells (Table S1). Two ecdysteroid kinase-like (EcKL) genes, *CG11892* and *CG10514*, increase more than 100-fold to levels of 880 and 163 tpm (FPKM) in later CL cells, but were not found in S14 follicle cells. Some EcKL family enzymes are thought to reversibly phosphorylate ecdysteroids to control their activity (Table S1). Stage 14 follicle cells and the CL also upregulate Drosophila yolk proteins, which have been proposed to store and release ecdysone during embryogenesis (see Scanlan et al. 2023; Table 2, Table S1).

While follicle cells have been inferred to synthesize 20E for the S9-10A pulse (Buszczak et al. 1999), it has remained unclear whether late follicle cells expresses all the genes needed to produce ecdysteroid(s) by biosynthesis from cholesterol. The three final biosynthetic enzymes are present in S12-S14 follicle cells (Deady et al. 2015; Knapp and Sun, 2017). We confirmed this expression, and also detected low levels of the remaining pathway genes in S14 RNAseq data (Table S1). In addition, the ecdysone importer Oatp74D (Okamoto and Yamanaka, 2020) was detected at S12 and S14, but not in earlier follicles (Table 2), and increased >5X further in CL cells (Table S1). Thus, ecdysteroid biosynthesis may be ongoing in follicle cells prior to ovulation and be stored. Ecdysone or later intermediates may also be taken up from the hemolymph to further sustain CL steroid production.

Changes in their cytochrome P450 (Cyp) gene expression in CL cells provided more evidence that CL cells remodel from follicle cells and strongly modulate steroid and lipid metabolism (Figure 4D). S14 follicle cells express 10 Cyp genes at the onset of CL formation, 4 of which, Cyp4p2, Cyp6a22, Cyp6a19, Cyp6a17, accounting for 63% of initial Cyp expression, are downregulated in the CL. However, more than 20 other Cyp genes increase, raising total CL Cyp expression 18-fold compared to S14 (Table S1). Highly upregulated genes include *Cyp4d8, Cyp313b1, Cyp9f2, Cyp4aa1, Cyp305a1, Cyp6a13* and others that are annotated as potentially involved in insect hormone biosynthesis. In the mammalian CL, lipid signaling involving prostaglandins, thromboxanes and ecosinoids is upregulated (Sugimoto et al. 2015; Fujinaga et al. 2025). Increased expression of some of these Cyp genes may activate similar pathways in the *Drosophila* CL.

CL production involves significant changes to follicle cell regulatory pathways. Egfr, a major source of signals to follicle cells increased 2X in early CL cells and 7X in the late CL. Timp, a major regulator of the extracellular matrix , increases 15X in the CL. The expression of genes involved in organelle function also remained active but at a lower level than in the organelle-enriched S14 oocytes. Since mRNAs for most of the genes are translationally activated at the maternal-zygotic transition, it was usually not possible to calculate the change from S14 follicle cells. Many mitochondrial genes outside this class such as the iron transporter Tim17a2, Tim17b, mfrn/Slc25a28, mtTFB1, Invadolysin, were strongly upregulated. ER genes such as Rtnl1 (8X), atl (50X), and Golgi genes increased such as Sec71, Syx4, SelG, Trs23, Rab19, Rab39, Naa60, DPCoAC (Table S1).

Egg laying is strongly regulated in a circadian manner (Menon et al. 2014; Kannan et al. 2012). We observed that the major genes involved in circadian regulation, including Clk, cyc, per, tim, ctrip, jet, vri, cwo, and cry were expressed at substantial levels in both early and late CL cells (Figure 4D; Table S1). We tested for evidence that events in the CL are subject to circadian regulation by collecting females at either 7AM or 7 PM, isolating CL cells and carrying out additional RNA seq (Table S1). The genes of the ecdysone biosynthesis pathway (except for shd, the last step) were all elevated at 7AM compared 7PM.

We also observed that some neuropeptide genes and receptors are expressed in our CL-enriched sequencing data. These genes may be expressed in neurons found in the calyx that would have been included in our CL-enriched material rather than in CL cells themselves.

### Some Dh44 pathway genes are expressed in late follicle cells and corpus luteum (CL)

S14 follicle cells express Dh44-R2 receptor mRNA and its levels rise further in the CL (Figure 4C). Additionally, the ortholog of CRH-BP (CG15537), turned on in the CL. Many genes potentially supporting cAMP-based signaling downstream from Dh44-R2 are also expressed in CL cells including *CrebB, Pde8, dunce* and *Gprk2* (Table S1, Figure 4C). To assess the function of Dh44-R2 in the corpus luteum, we assayed egg production following *Dh44-R2* knockdown using 4 different mature follicle and corpus luteum specific drivers-R47A04, R49E12, R10E05, R42A05, and 11G06 (Deady et al. 2015). Compared to controls, Dh44-R2 knockdown driven by each line produced a significant 28-36% drop in egg production (Figure 4E).

In contrast to terminal filament knockdown, Dh44-R2 knockdown with R49E12-GAL4 did not alter GSC division or cyst production in the germarium (Figure 4G). Germaria in these ovaries (Figure 4G, inset) contained normal numbers of cysts and dividing GSCs, indicating that early oogenesis proceeds normally. However, late stages of follicle development, maturation and corpus luteum formation were strongly affected (Figure 4F-G; Figure S2E). Fewer stage 10-14 follicles were observed in these ovarioles than controls and some lacked S10B-14 (Figure 4F). In some ovarioles, expanded CLs were observed (Figure S2E, arrow). These results suggest that Dh44-R2 acts in two places that are spatially and functionally separable. In the terminal filament, it controls GSC division and cyst production. In mature follicle cells and the corpus luteum, it mediates follicle number, ovulation and CL completion (Figure 4H). Defects in egg completion due to disrupted Dh44 signaling in late follicles and corpora lutea may explain the dramatic loss of hatching we observed when Dh44 signaling was disrupted.

### Dh44-R2 regulates ovariole activity in an ovariole-by-ovariole manner

In wild type ovaries under favorable conditions (Figure 5A), each ovariole contains a germarium with a prominent TF, usually 6 developing and 1 mature follicle, as well about 1 follicles worth of CL cells attached to the oldest follicle. We quantitated the number of normal and inactive ovarioles in a strong Dh44-R2 KD (Figure 5B, C), and in Dh44-R2 CRISPR null mutant H21ovaries (Figure B, D). Both mutants contained an average of 6 active and 10 inactive ovarioles. “Normal” ovarioles had an active germaria and usually one stage 14 follicle. “Inactive” ovarioles had a reduced germarium, lacked a mature S14 (Figure 5C-D), expanded CL, and had 1-2 fewer S10A-S14 follicles (Figure 4H). We believe that this tendency to control ovarioles as units revealed in these experiments reflects normal processes what have not been widely appreciated. However, complete functioning of this system may not be possible when key mediators like Dh44 signaling have been disrupted. In mutants, even “normal” ovarioles appeared to contain subtle deviations from wild type suggesting that over time, further declines in functional egg production might take place. Moreover, despite potentially fewer active ovarioles and ovulation events, when Dh44 signaling was disrupted globally or knocked in CL cells, the number of CL cells was consistently larger (Figure 4G; Figure 5A,C,D; Figure S2E)

**Figure 5:**
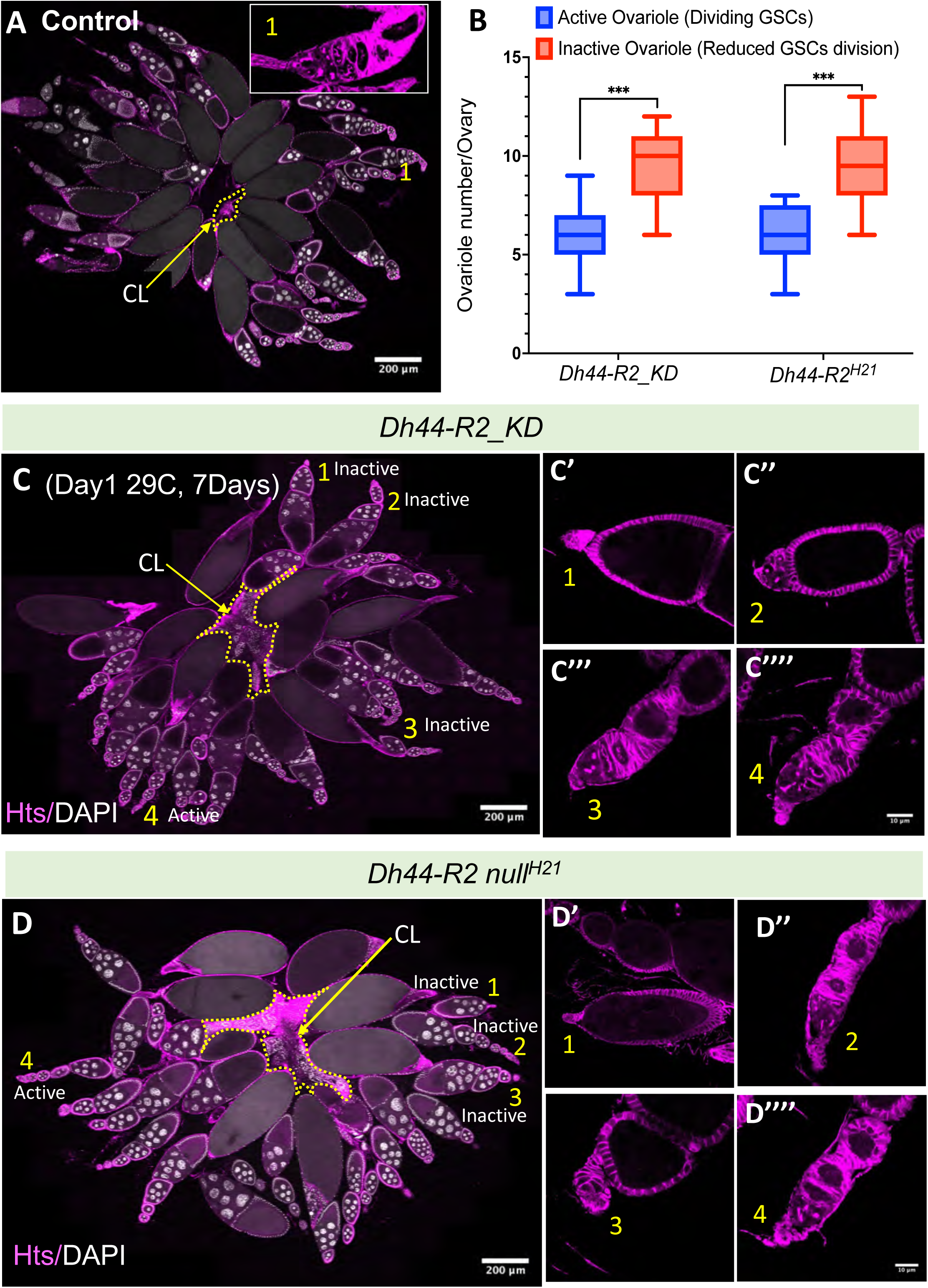
Terminal filament Dh44-R2 is required for ovariole-level regulation of egg production. **(A)** Control ovary showing active ovarioles with mature eggs, magnified view of the germarium, showing developing germline cysts and CL region is compact and small (outlined by yellow dotted line). **(B)** Number of active and inactive ovarioles per ovary in *Dh44-R2* knockdown and *Dh44-R2^H21^* mutant. Ovarioles were scored as active or inactive according to germarium morphology, GSC division, and the presence of mature eggs.N = 22 ovaries per genotype, paired two-tailed t-test ***P < 0.001. **(C)** Ovary from *Dh44-R2* TF knockdown (Dh44-R2_KD), showing a mix of ovariole states. Ovarioles 3 and 4 are near active, with dividing GSCs and differentiating cysts and producing mature eggs. Ovarioles 1 and 2 are inactive, with arrested GSC division and cyst differentiation. **(C’-C’’’’)** Magnified views of the germarium of ovarioles 1-4 in C. Germarium of the inactive ovarioles 1 and 2 show arrested GSC division and cyst differentiation (C’, C’’), whereas those of the active ovarioles 3 and 4 contain differentiating cysts (C’’’, C’’’’). CL (dotted line) markedly enlarged and irregular compared with the compact controls. Scale bars, 200 μm (C) and 10 μm (C′-C’’’’). **(D)** Ovary from *Dh44-R2^H21^* null mutant, showing inactive ovarioles (1, 3) and active ovarioles (2, 4). **(D’-D’’’)** Magnified views of the germarium of ovarioles 1-4 in D. Germarium with arrested cysts (D′, D‴) and with actively differentiating cysts (D’’, D’’’’). Hts labels fusomes and cell membranes; DAPI marks nuclei (A,B,C). Scale bars, 200 μm (A,C,D) and 10 μm (D’-D’’’).

## DISCUSSION

### Two highly conserved structures control follicle development within insect ovarioles

The studies reported here implicate terminal filaments as key sites for importing the neuroendocrine regulator Dh44, and possibly other regulators, that modulate egg production and harmonize it with the overall physiological state of the female, and her current environment. These major roles help explain why TFs are found at the anterior tips of insect ovarioles in *Drosophila*, and diverse if not all other insect species (Büning, 1994). TF’s also contribute to egg production by importing molecules into the vicinity of germline stem cells that are needed to maintain lipid droplets and cyst formation (Maurya and Spradling, 2026).

Our experiments argue that the TF does not function alone, but acts within the ovariole in partnership with maturing follicles and another conserved structure, the corpus luteum. *Drosophila* corpus luteum gene expression implies that somatic follicle cells remodel into steroid-secreting cells that impact sex-specific levels of circulating hormone (Harshmann et al 1999), much like their mammalian counterparts. CL expression of new Cyp genes indicates that they may, like the mammalian CL, produce a steroid that differs from the major ovarian steroid regulator, 20-hydroxy ecdysone. These findings support the view that corpora lutea arose before the evolution of mammalian estrus cycles and pregnancy.

The TF and CL regulatory centers within each ovariole appear to locally cooperate to ensure that ovarioles contain one germarium and about six developing follicle under most circumstances (Figure 6A). Since ovarian nerves, that contact only the basal region of each ovariole in both ovaries, ultimately control which single ovariole is activated, the brain ultimately controls which ovulate is activated at any given time, while ensuring that multiple ovarioles do not ovulate, thereby preventing oviduct blockage. After each ovulation, an unknown signal is likely sent from the base of the activated ovariole to its terminal filament and cap cell, which causes one of its GSCs to commit to another a single cell division (Figure 6A). This would ensure that for each ovulation, another cyst begins development and enters the chain of developing cysts and follicles, maintaining their number. (A separate system would have to exist to compensate for cysts or follicles lost by apoptosis.) Maintaining the ovarioles follicle content in this way probably limits the ovary’s size, shape and weight to a range consistent with adult locomotion and flight. Our studies imply that direct Dh44 signaling in the ovariole is essential for TF and CL cells coordinate properly to carry these important functions.

**Figure 6:**
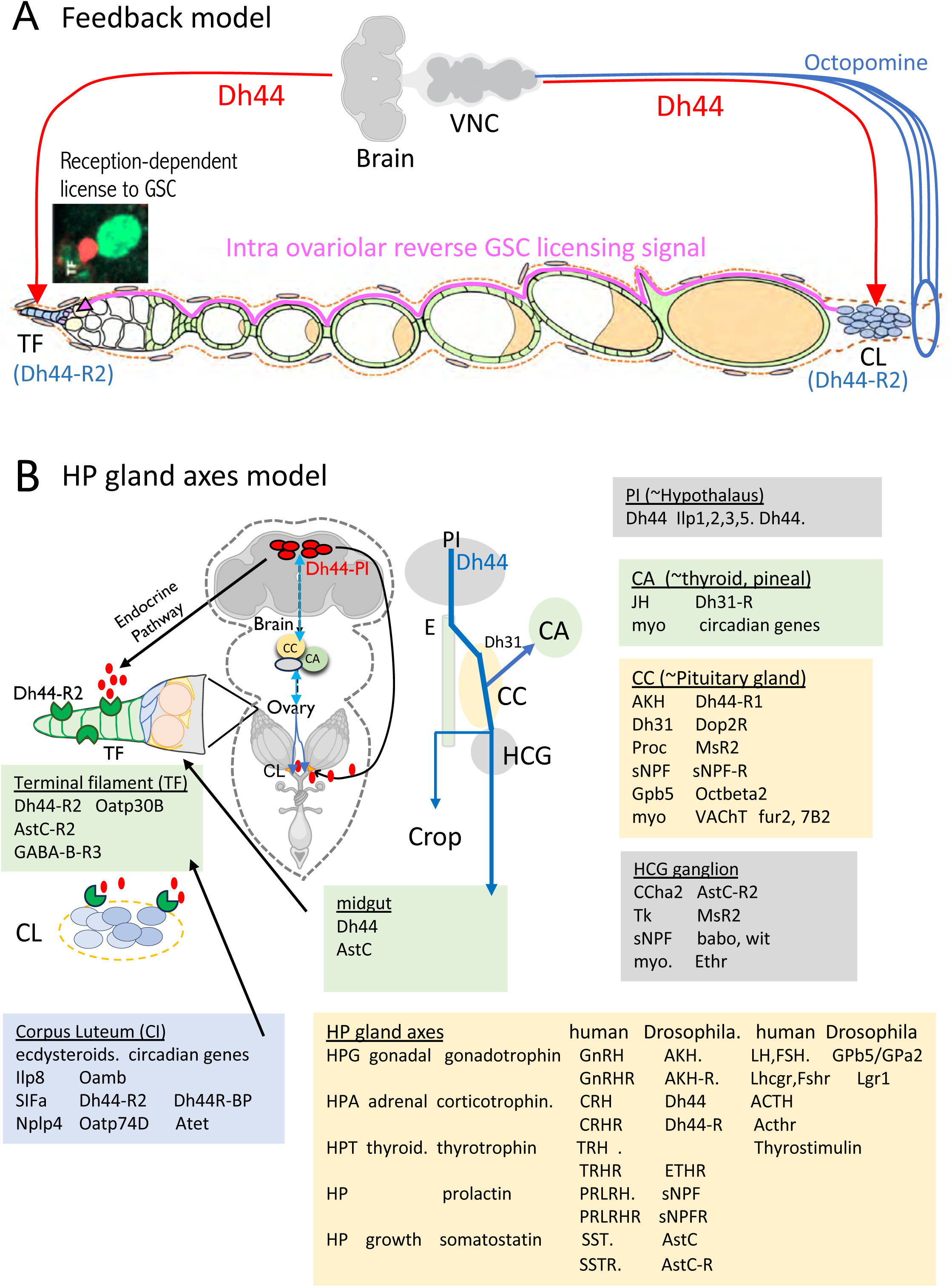
**(A)** Working model for Dh44-dependent regulation of ovariole activity for egg development. Dh44 released from the nervous system act on Dh44-R2 in the terminal filament at the anterior tip of the ovary, providing a reception-dependent license to the germline stem cells (GSCs). Dh44 also acts on Dh44-R2 in the corpus luteum (CL), which is innervated by octopaminergic neurons (blue). From the CL, an intra-ovariolar reverse licensing signal (magenta) travels along the ovariole to the germarium to support GSC activity, linking late follicle development to GSC division. **(B)** Hypothalamic-pituitary (HP) axes model. Dh44-expressing neurons in the pars intercerebralis (PI, analogous to the hypothalamus; red) signal to the ovary through an endocrine pathway, acting on Dh44-R2 (green) in terminal filament (TF) cells and in the corpus luteum (CL). Dh44 neurons connect the PI to the corpora cardiaca (CC, pituitary-like), which in turn connect to the corpora allata (CA, thyroid- and pineal-like) and the hypocerebral ganglion (HCG), with projections to the crop and midgut. Boxes list genes expressed in each tissue, including receptors and signaling molecules in the TF, CL, CA, CC, HCG, and midgut. The table (HP gland axis) compares the human and *Drosophila* counterparts of the HP gland axis: gonadotropin (HPG), corticotrophin (HPA), thyrotrophin (HPT), prolactin, and growth hormone/somatostatin.

### Ovarioles integrate egg production with neuroendocrine-mediated homeostasis

Insects have long been proposed to contain neuroendocrine hormonal axes similar to those in mammals based on comparative anatomical studies (Scharrer and Scharrer, 1942; Hartenstein, 2006). However, until recently, it was believed that invertebrates had a simpler neuroendocrine system and that key neuroendocrine regulators that were retained had diverged sharply in function. This belief did not seems at odds with the observation that *Drosophila* express many conserved genes that function in all the vertebrate HP gland axes (Hughson et al. 2021; Zhu et al. 2024; Koyama et al. 2025; Figure 6B). Recently, advances in Drosophila neurobiology have further solidified the view that insects contain partially conserved neuroendocrine system at both the anatomical and genetic levels (Hückesfeld et al., 2021; McKim et al. 2026). How neuroendocrine factors regulate the ovary beyond producing diffusible hormones like insulin and ecdysone, that control the rate of growth and act at checkpoints, has remained unclear. Between S8 and S14, ecdysone produced by follicle cells also likely acts locally (Buszczak et al. 1999; Carney and Bender, 2000; Ables and Drummond-Barbosa, 2010; Morris and Spradling, 2012; Domanitskaya et al. 2014; Hsu et al. 2019; Ghosh et al. 2025). Our findings show the direct involvement of high level neuroendocrine mediators, like the conserved CRH ortholog Dh44 that is produced in the PI, although we do not know the site of synthesis of the Dh44 molecules that bind to the TF and CL.

Two other receptors, AstC-R2 and GABA-B-R3 are also expressed in the TF. AstC is produced by midgut enteroendocrine cells (Marianes and Spradling, 2013; Buchon et al. 2013) Knockdown of GABA-B-R3 using the TF-focused GAL4 driver in adults reduced the rate of egg production (Figure S3), supporting the idea that this ligands is also imported and functions in TF cells. Moreover, two organic anion transporters, Oatp30B and Oatp74D, are also expressed in the in the TF at levels that vary during development (Slaidina et al. 2020; Slaidina et al. 2021; Maurya and Spradling, 2026) and in the CL (Table S1).

Using current data regarding adult neuroendocrine gene expression from Zhu et al. (2024) and this study, as well as gene orthology information from Flybase, we summarize most known neuroendocrine factors in adult neuroendocrine (Figure 6B). However, they also contain many neural transmitter receptors, ion channels, and other proteins that probably influence signaling levels. How these factors are regulated and interact to govern Drosophila neuroendocrine axes largely remains to be determined experimentally.

### Dh44 disrupts egg laying by changing follicle regulation within the ovariole

Dh44 and Dh44-R2 are known to function in Drosophila Malphigian tubules (kidney) in stress tolerance and for fluid transport to maintain water homeostasis (Cannell et al. 2016). Suppression of Dh44 signaling raises desiccation tolerance, indicating it functions in the Malphigian tubules to signal diuresis. Many tissues including the oviduct express water channels at higher levels than in the ovariole, and appear unaffected in Dh44 mutants. Oocytes have a special requirement for water uptake during maturation and activation (Mahowald et al. 1983; Mauryama et al. 2015; York-Andersen et al. 2021), a function that requires aquaporins. We found that TF-specific knockdown of Drip reduced egg laying twofold (Figure S3A). However, it is unlikely that a primary function of Dh44 reception in the TF and CL is simply to manage water balance, whose regulation is impacted by many mechanisms. Ovarioles may also manage water requirements in the early ovariole to limit import of precursors into the germarium and early stage follicles as part of germ cell quality control. Dh44 also assists egg laying during stress (Gershon et al. 2025).

Disruption of Dh44 signaling appeared to disrupt a normal balance between the calyx, the TF and the neuroendocrine axis. Ovarioles no longer behaved in an approximately equivalent manner, with some maintaining relatively normal activity and others that quickly lost the ability to mature and ovulate eggs, as indicated by the absence of mature stages. Additionally, 20-40% of the eggs that were laid failed to hatch. We did not rule out that further decreases in the ability of eggs support development occured after one week of knockdown. In the future it will be informative to study changes in egg production where only physiological parameters such as nutrient levels and other environmental parameters are varied, to see if ovariole-specific changes are used as a reversible control mode.

### CL induction in Drosophila and mammals show extensive parallels

The sequence of events leading to the formation and regression of the mammalian corpus luteum has been extensively studied (reviews: Stocco et al. 2007; Stouffer et al. 2013). In mammals, prior to ovulation estrogen activates SF-1 and starts a process that leads to a burst of luteinizing hormone (LH) and eventually to ovulation. Drosophila follicles undergo a complex sequence of changes leading up to eggshell synthesis and ovulation that are initiated by ecdysone (Sun et al. 2008; Knapp and Sun, 2017) and followed closely by induction of the SF-1 ortholog ftz-f1 (Knapp et al. 2020). The LH receptor ortholog Lgr1 is probably expressed at a low level in late follicles based on microarray data (Tootle et al. 2011; Table 2) and RNAseq Table S1. Although a functional role for Lgr1 in CL formation has not been tested, Hnt expression is downregulated, Sim and Tango are upregulated (Knapp et al. 2020; Ormas et al. 2023) after which the follicle continues toward ovulation and CL production. Insulin like peptide 8 (Ilp8) is activated in S14 follicles (Ormas et al. 2025) and continues at even higher levels in the CL (Table S1).

Prostaglandins (PGs) are key regulators of CL production in mammals. PGE2 signaling is differentially activated during luteal formation and PGF2α signals luteal regression, which acts through its receptor to activate pro-apoptotic signaling in luteal cells via TNFα, Fas/FasL and downstream caspase activation (Arosh et al., 2004; Stocco et al., 2007). *Drosophila* contain orthologs of core PG synthesis and signaling components: *Peroxinectin-like* (*Pxt*), the cytosolic prostaglandin E synthase (*cPges/Ptges3)*, microsomal PGE synthase 2 (mPges2/Ptges2), the proposed PgF synthase *CG10638/Akr1c19* and the *Pgr/Ptger4* gene encoding the only established *Drosophila* prostaglandin receptor (Tootle et al., 2008; Mellentine et al. 2024; Fujinaga et al. 2025). *Pgr* mRNA increased more than tenfold between S14 and early CL cells. The PGE synthase cPges is highly expressed in late follicle cells and maintained at fourfold lower levels in CL cells. The proposed PGF synthase CG10638 is low in S14 follicle cells, upregulated in the early CL and increases 1.5X further in late cells (Table S1).

CL gene expression suggested that a PG-induced apoptotic program acts in the *Drosophila* CL. The TNF receptor genes *wengen* (*wgn*), and *grindelwald* (*grnd*), their ligand *egr*, and the initiator caspase *Dredd* were all upregulated in the CL [Table 2]. Expression of the core apoptotic machinery downstream of the receptors also increased. *Dredd*, the *Drosophila* homolog of mammalian caspase-8, is the apical caspase of the Egr pathway. It can engage the initiator caspase *Dronc* (the caspase-9 homolog), which in turn activates the effector caspases *Drice* and *Dcp-1* (functionally related to caspase-3/7). These changes support the idea that the *Drosophila* CL activates an apoptotic program that parallels mammalian CL regression. Other components of the apoptotic machinery were also upregulated in the CL, and their expression increased progressively from early to late CL stages. These included both *Drosophila* Bcl-2 family genes, *Debcl* and *Buffy*. *Debcl* is a pro-apoptotic Bcl-2 homolog and a component of the *Drosophila* cell death machinery (Colussi et al., 2000; Clavier et al., 2015). *Buffy* is the second Bcl-2 family member, and it functions mainly as a pro-survival (anti-apoptotic) regulator that helps preserve mitochondrial integrity (Clavier et al., 2015). Thus, many of the apoptotic pathway genes involved in turnover of the mammalian CL are likely to function in *Drosophila* CL regression.

### Changes in CL cells during maternal aging

Each corpus luteum in young mated females actively producing eggs corresponds to approximately one follicular epithelium in its original anterior-posterior orientation, but lacking posterior follicle cells (Deady et al. 2015; Figure 4A). Any individual CL persists about 12 hours, given their slow increase despite production of 2 eggs/ovariole/day. By two weeks of age, the number of CL cells has increased, and a yellow/brown pigment becomes more easily visible. Differences in gene expression between 5-6 day and 16-20 day CLs suggest that this accumulation is largely due an increased number of follicles that fail to normally complete the follicle cell to CL cell transition. These include genes involved in eggshell formation (CG31661, Cp15) that should have turned off as they fall to low levels in early CL, but are found at high levels in late CL. Genes that mediate immune responses to bacteria also strongly increase late (IM18, DptB, GstD5), indicating that the calyx region may become a site of bacterial invasion. Apoptosis genes also rise. Genes involved in steroid and lipid metabolism also increase substantially, including the ecdysone 22 kinase CG6908 (50X), and modifiers of arachidonate/ecosinoid/prostaglandin metabolism CG1941 (40X), DGAT2/ CG1942 (40X) and CG33178/MGST1 (6X). Thus, biologically significant changes in the ecdysteroids and lipid signals produced in the late CL may also change. Human ovaries also retain some old CLs, although whether this is due to an arrest of CL development, is unknown.

In mammals, the yellowish color has been ascribed to a buildup of carotenoids that contaminate cholesterol-rich lipid particles taken up to support steroid production, but other pigments have not been ruled out. Expression of *Drosophila santa maria* encoding a scavenger receptor that can transport carotenoids is substantially induced in the CL, but two other genes relevant genes, *ninaD* and *hiro*, are not. Moreover, the *white*, *scarlet* and *brown* genes that are required for pteridine pigment production, and *cardinal*, *cinnabar*, and *vermillion* are not expressed in CL cells. Xanthine-related genes such as karmoison which is involved in ommochrome biosynthesis are induced 2X in CL cells (Table S1). Thus, it is plausible that the yellowish color is due to conserved changes in lipid gene expression that take place in the late CL.

### *Drosophila* provides opportunities to study aspects of female reproductive regulation that were formerly thought to have diverged

The discovery that female reproduction displays much greater evolutionary conservation than initially supposed represents a trend that has been observed as more organ systems are analyzed at the cellular and genetic levels across a broad range of animals. The early observation that CRH receptors and CRH-BP are found in the monkey corpus luteum provides an example (Stouffer et al. 2006; Stouffer et al. 2007). These authors proposed that CRH induces and maintains the mammalian CL (Stouffer et al. 2013). Our studies underscore the significance of those findings by showing that a CRH ortholog also is associated with CL formation in a distant species, Drosophila. The amount of CL increased when Dh44 signaling was reduced or eliminated. Our findings suggest that further studies of Drosophila reproduction can help advance our understanding of neuroendocrine regulation, ovulation and corpus luteum formation and function, in a broad range of animals, including humans.

## MATERIALS and METHODS

### Data Availability

### HPG axis gene expression

RNA sequencing data were previously reported in Zhu et al. (2024) and are available GSE243037.

### Follicle Cell gene expression

RNA sequencing of intact and defolliculated stage 14 follicles was previously reported in Pang et al. 2023; data are available at GSE229943.

Greenblatt et al. 2019 data are available https://www.ncbi.nlm.nih.gov/sra/PRJNA573922.

Staged microarray expression data reported in Tootle et al. 2011 is available at GSE29815. The calyx RNA-seq data reported here has been deposited in under GSE358423.

### Fly Genetics

*Drosophila melanogaster* stocks were reared on standard cornmeal-agar medium at room temperature. Oregon R flies served as the wild-type control in all experiments. Enhancer trap lines (e.g. PZ00275) are from Karpen and Spradling (1992), and Gal4 lines such as R11A12, R17H07 and R49E12 are described in (Jenett et al., 2012; www.janelia.org/gal4-gen1) and MiMIC-based GAL4 lines are described (Nagakar-Jaiswal et al. 2015). The following stocks were acquired from the Bloomington Drosophila Stock Center (BDSC) *Act5C-GAL4*, #4414; *elav-GAL4,* # 8765; *bab1-GAL4,* #6802; *C587-GAL4*, #67747; *Tdc2-GAL4*, #69566; *Dh44-R2^[MI09411-TG4.2]^*, #66865 (Dh44-R2-T2A-GAL4); *GABA-B-R3^CR00662-TF4.0^*, #78976; *Drip^[MI00887]^*, #66782; *UAS-GFP. nls*, #4775; *UAS-Dh44-RNAi*, #25804; R49E12, #38693; 47A04, #50286; *UAS-Drip-RNAi*, #44661. The UAS-RNAi lines *Dh44-RNAi*, #108473, #45054; *Dh44-R2-RNAi* #102292, #109558, #43313, #43314; *GABA-B-R3-RNAi*, #50176; UAS-Drip-RNAi, #51936 were obtained from Vienna Drosophila Resource Center (VDRC). The R10E05, and R42A05 *Gal4* lines were obtained from Janelia FlyLight. Unless stated otherwise, all crosses were set up and kept at 25 °C. To achieve temporal control over gene knockdown, we combined *bab1-GAL4* with the temperature-sensitive repressor *tub-GAL80^ts^*. Crosses were kept at 18 °C, a temperature at which *GAL80^ts^* suppresses *GAL4* activity throughout development. Newly eclosed adults were then transferred to 29 °C, which inactivates *GAL80^ts^* and allows *GAL4*-driven RNAi expression at the desired stage.

### Dh44 and Dh44-R2 CRISPR null fly generation

Null mutants were generated using CRISPR system. Maximum stringency including NGG only strategy was applied, the leading 15 nucleotides (nt), including the 3nt-PAM plus 12nt seeding sequence was carefully selected for optimal targeting during gRNA design, along with the framing sequences for subsequent homology arm repair, to rule out potential off targets. Two gRNA were designed to flank the targeted region for genomic DNA deletion to generate CRISPR null mutants. Each gRNA was cloned into pDCC6 (AmpR) plasmids for Midi prep. The single-stranded OligoDeoxyNucleotids (ssODNs) used as template for homology-directed repair includes a *EcoRI* restriction enzyme sequence of 5’-GAATTC-3’ in the middle, along with 97nt arm sequence on each end to make a total of 200nt in length. The ssODNs introduce a *EcoRI* site for future screening and potential uses. Both corresponding gRNAs (260ng/μl each) with the ssODNs (150ng/μl) mixture was sent to GenetiVision for injection service into vas-Cas9 (BDSC#51323) embryos. All hatched flies were collected, and singly crossed with balancer stocks, Gla/SM6a stock used for second chromosome and BDSC#9546 used for third chromosome balancing. Genomic DNA (gDNA) of grouped F2 progenies were extracted for positive screening using PCR with primers flanking beyond the deleted region, presence of specific band size was used to determine successful gDNA deletion by CRISPR. PCR product from the correct band size were sequenced to verify CRISPR deletion with *EcoRI* site insertion. For each successful independent CRISPR injection, the final stable CRISPR null stocks were created by balancing a single male fly with one chromosome carrying CRISPR deletion and the other chromosome being the balancer. Three for Dh44, and 6 for Dh44-R2 independent CRISPR null stocks were generated.

Out of 149 injected embryos, 3 were found to carry CRISPR deletion for Dh44 gene. 797bps gDNA deletion were made which deletes the 33 amino acids of the mature 44 peptide, no frame shift rendered. For screening of Dh44 nulls, forward primer: GCACGATTTCATCGTCACCG and reverse primer: ACTCGCTTTGTTACCGAGCA were used. PCR band size expected 883bps with deletion versus 1674bps without deletion. For Dh44-R2 CRISPR null, more than half of the gDNA that encodes the seven transmembrane region in their GPCR structure were deleted. Out of 69 injected embryos, 6 were found to carry CRISPR deletion for Dh44-R2 gene. 5431bps gDNA deletion were made, no frame shift rendered. For screening of Dh44-R2 nulls, forward primer: TCCAATCTCATTCCCACCCG and reverse primer: TGGCGCACCTCTGAGTTAAG were used. PCR band size expected 540bps with deletion versus 5965bps without deletion.

### Egg laying assay

Egg-laying assays were performed using molasses-agar plates (35 × 10 mm Petri dish lid). A small amount of wet yeast paste was applied to the edge of each plate to stimulate oviposition. Five females and five males were placed together in a collection bottle, with the plate fitted into the bottle opening as the egg-laying surface. Flies were allowed to lay eggs for 24 h, after which plates were replaced and the eggs laid were counted. Counts were recorded every 24h, and each experiment was performed in triplicate.

### Immunohistochemistry

Ovaries were collected from adult *Drosophila melanogaster* females by dissecting them in Grace’s insect medium. The tissue was then fixed for 20 min at room temperature in 4% paraformaldehyde prepared in PBS. After fixation, ovaries were rinsed in PBST (PBS containing 0.01% Triton X-100) and incubated in 5% normal goat serum (NGS) for 1 h to reduce nonspecific antibody binding. Samples were then incubated with primary antibodies, diluted in the same blocking solution, overnight at 4 °C. The next day, ovaries were washed several times in PBST to remove unbound antibody and incubated for 2 h at room temperature with secondary antibodies diluted 1:200. Nuclei were labeled with DAPI (0.5 µg/mL), and the ovaries were mounted in Vectashield. The following primary antibodies were used: mouse anti-Hts (1:100; DSHB), chicken anti-GFP (1:200; aveslabs), nc82 anti-Bruchpilot, Brp (1:50; DSHB), Phalloidin (1:200, Invitrogen).

### Confocal imaging and processing

Images were acquired on a Leica STELLARIS 8 DIVE multiphoton confocal microscope using 20× and 40× oil-immersion objectives. Confocal z-stacks were collected at 1 µm intervals at a resolution of 1024 × 1024 pixels. Image processing and analysis were performed in Fiji (ImageJ).

### Calyx sample preparation for bulk mRNA sequencing (RNA-seq) and data analysis

Total RNA was isolated from dissected calyx regions of ovaries collected from females at day 4-5 and day 17,18, 20. For each sample, approximately 30 pairs of ovaries were dissected in cold PBS. The ovariole chains and eggs were removed, and only the calyx region was retained. Tissues were collected by brief centrifugation, and excess PBS was removed. Samples were then resuspended in TRIzol Reagent (Thermo Fisher Scientific), and total RNA was extracted.

Purified total RNA was quantified using the Qubit RNA High Sensitivity (HS) Assay Kit (Thermo Fisher Scientific), and RNA integrity was assessed with the Agilent RNA 6000 Pico Kit on a 2100 Bioanalyzer System (Agilent Technologies). Libraries from calyx samples were prepared using the TruSeq Stranded mRNA Library Prep kit (Illumina) according to the manufacturer’s instructions. Libraries were sequenced on an Illumina NextSeq 500 platform as 75-bp single-end reads. Stage 14 RNA seq data is from Pang et al. (2023).

Sequence reads were processed with mapping to the *Drosophila melanogaster* BDGP6 genome and quantification using tophat2 and cufflinks packages. For each sample, a file include FPKM values for individual genes were generated for downstream analyses.

### Statistical analysis

Each experiment was repeated independently at least three times. Sample sizes (N) and the statistical tests applied are given in the corresponding figure legends. Unless otherwise noted, data are shown as mean ± SEM. Statistical analyses and graphs were generated in GraphPad Prism [Version 11.1.0(218)]. Differences between two groups were assessed with a two-tailed unpaired Student’s *t*-test, and *p* < 0.05 was considered statistically significant.

## SUPPLEMENTARY MATERIALS

### SUPPLEMENTARY FIGUREs

**Figure S1:**
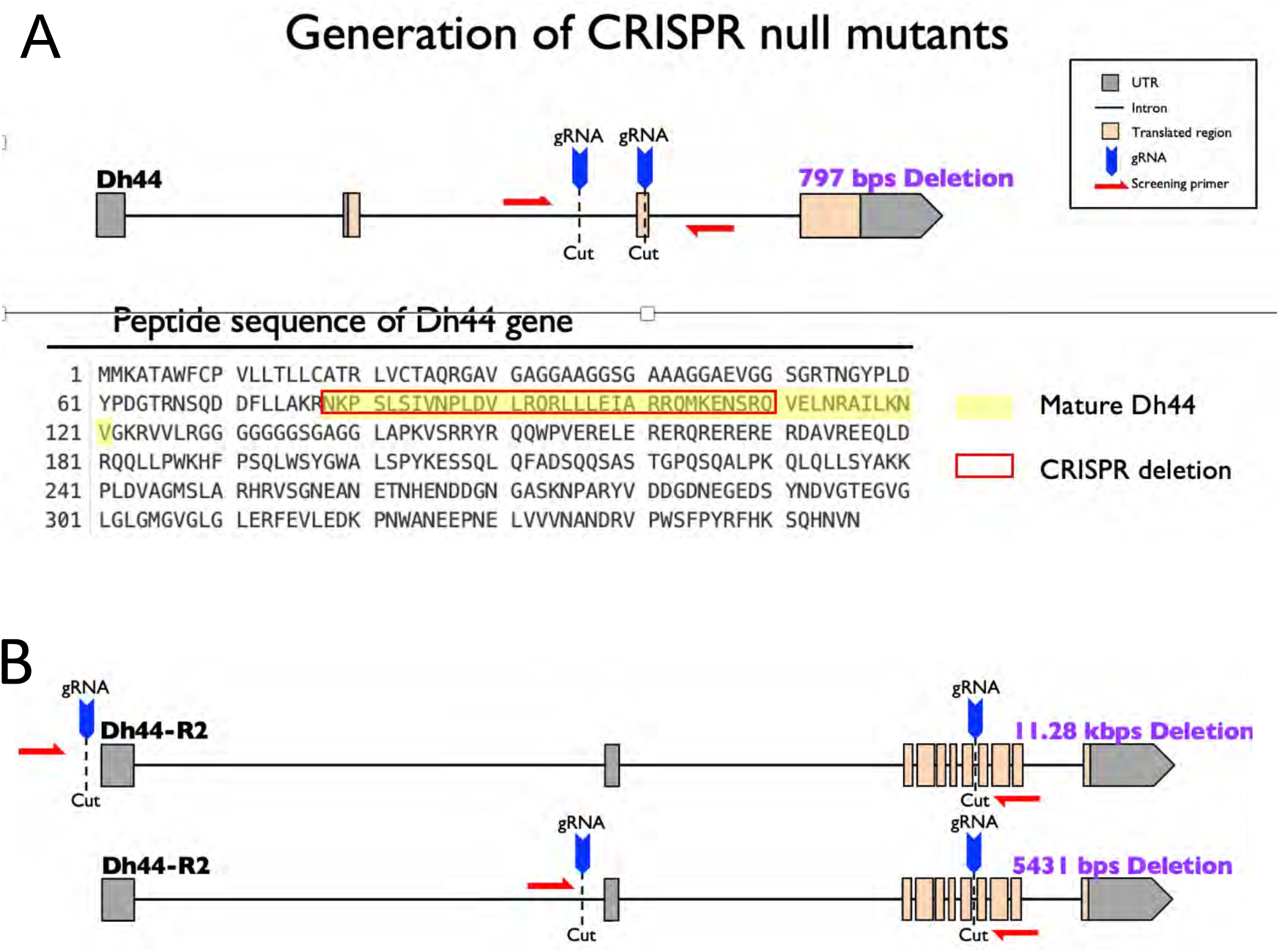
Generation of Dh44 and Dh44-R2 mutants. **(A)** Schematic of the *Dh44* gene and the CRISPR/Cas9 strategy used to generate the *Dh44* deletion allele. Boxes represent exons (translated regions in beige; untranslated regions in gray), and blue arrowheads mark the positions of the two gRNAs and their cut sites. Red arrows indicate the primers used for genotyping the deletion. The deletion removes 797 bps of the *Dh44* locus. Below, the Dh44 peptide sequence is shown, with the mature Dh44 peptide highlighted in yellow and the region removed by the CRISPR deletion outlined in red. **(B)** Schematics of the *Dh44-R2* receptor loci and the CRISPR/Cas9 deletion strategies. For *Dh44-R2*, two independent deletion alleles were generated using different gRNA pairs: an 11.28 kbps deletion and a 5431bps deletion. Exons are shown as boxes (coding regions in beige; untranslated regions in gray), blue arrowheads indicate gRNA target sites and cut positions, and red arrows indicate genotyping primers.

**Figure S2:**
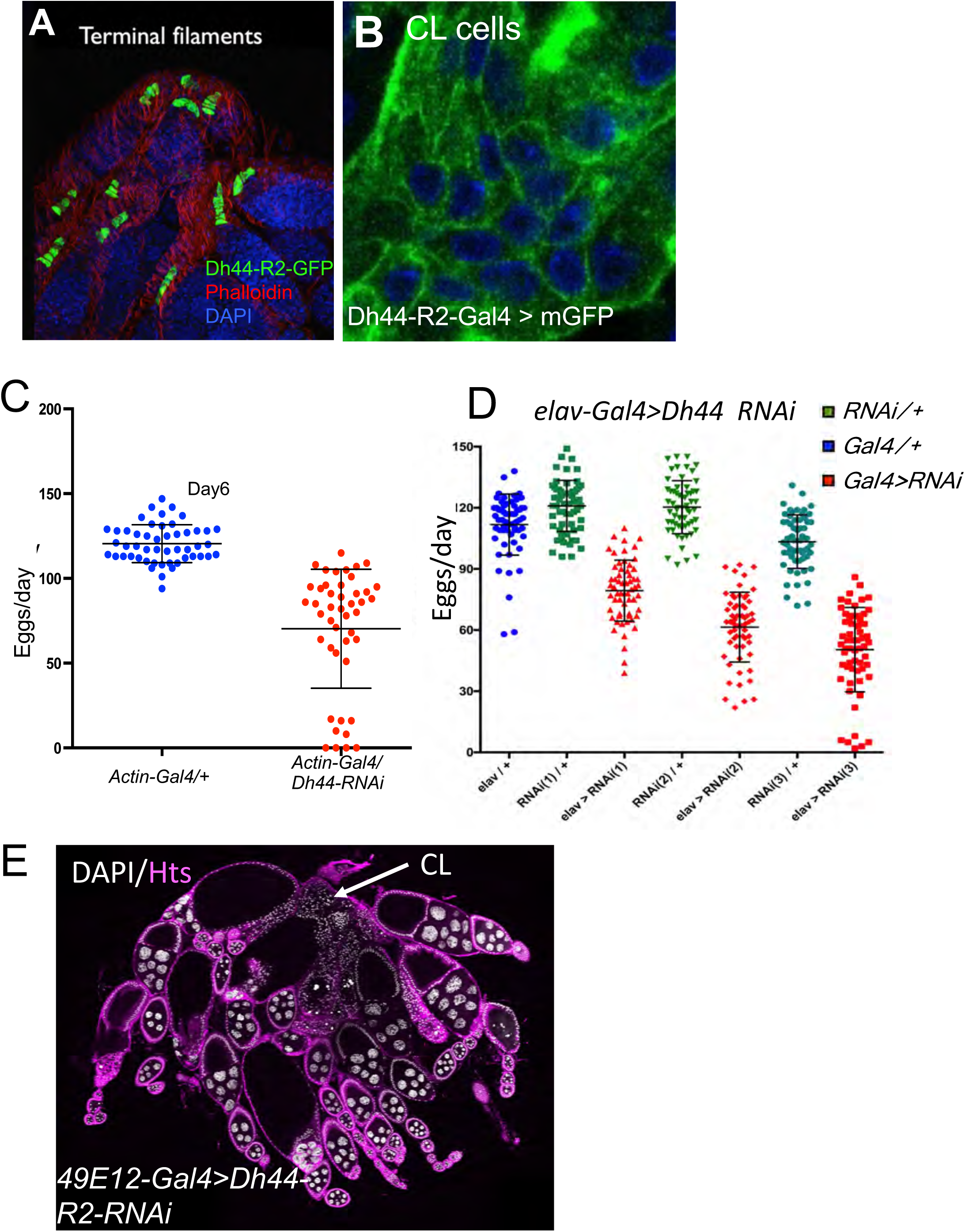
Dh44 and its receptor Dh44-R2 are required for female fecundity. **(A)** Expression pattern of *Dh44-R2-Gal4* driving membrane-tethered GFP (mGFP) in the ovary. Dh44-R2 expression in the terminal filaments. **(B)** Corpus luteum cells expressing Dh44-R2 receptor. **(C)** Eggs laid per day on day 6 by control (*Actin-Gal4/+*) and ubiquitous *Dh44* knockdown (*Actin-Gal4/Dh44-RNAi*) females. Ubiquitous knockdown of *Dh44* markedly reduced egg production. **(D)** Eggs laid per day by females with neuronal knockdown of *Dh44* using *elav-Gal4* and three independent *Dh44* RNAi lines (1-3). Controls are *elav-Gal4/+* and each *RNAi/+* line alone; experimental females are *elav-Gal4>Dh44-RNAi*. Neuronal knockdown with all three RNAi lines reduced egg production relative to both controls. Data are mean mean ± SD. **(E)** Ovary from a *49E12-Gal4>Dh44-R2-RNAi* female, in which *Dh44-R2* is knocked down in the corpus luteum and late follicle cells, stained with DAPI to label nuclei and Hts to label follicle cell membranes and fusomes. The arrow marks the CL region, where late-stage follicles are degenerating.

**Figure S3:**
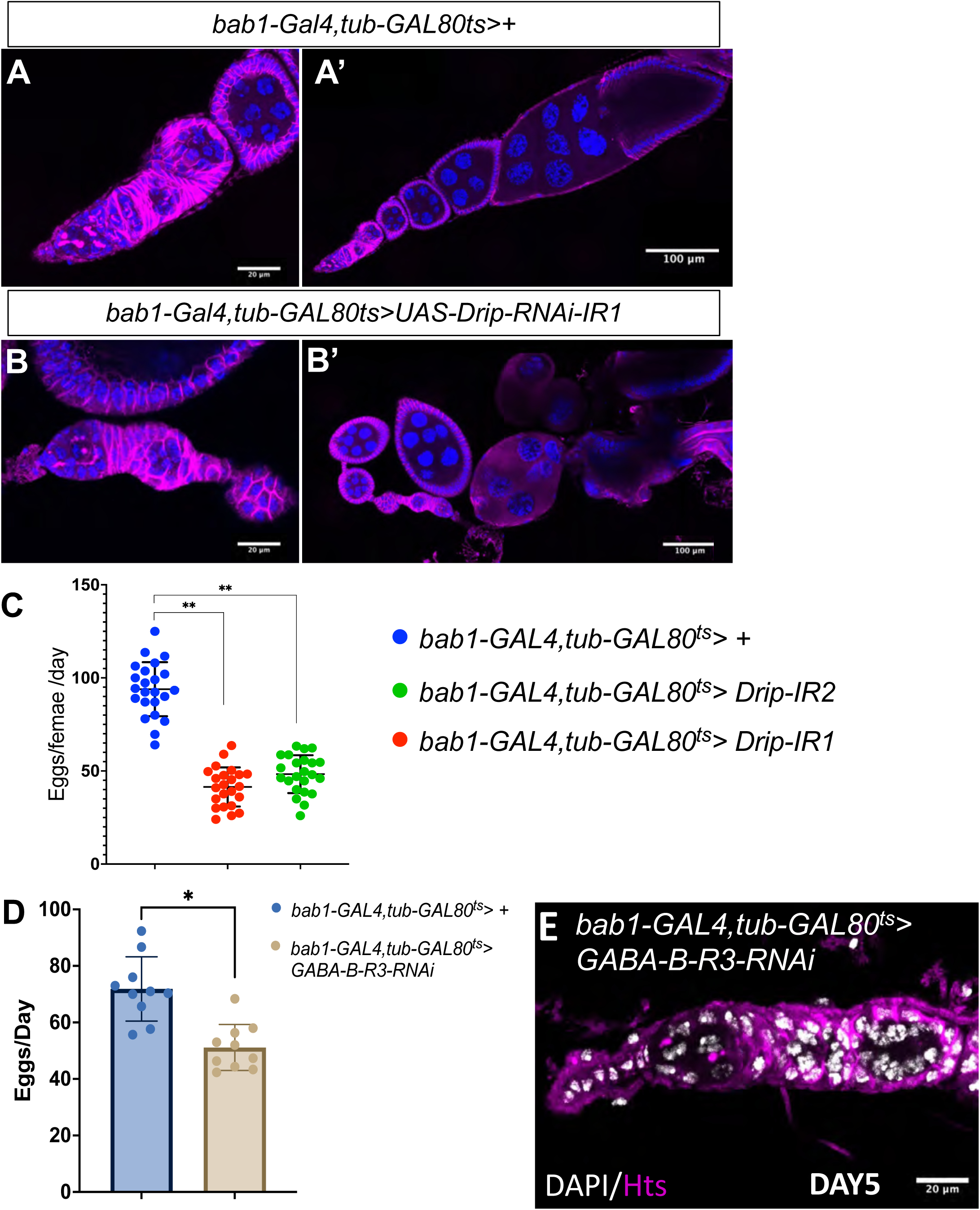
Aquaporin Drip and GABA-B-R3 function in the terminal filament to support cyst differentiation and normal egg production (A, A′) Control ovariole (*bab1-GAL4, tub-GAL80ts>+*) showing the germarium and early egg chambers (A) and a full ovariole with a chain of developing follicles (A′), scale bars, 20 μm (A) and 100 μm (A′). **(B, B′)** Ovariole from TF-specific *Drip* knockdown (*bab1-GAL4, tub-GAL80ts>UAS-Drip-RNAi-IR1*) showing a germarium with few cysts and a disorganized, shortened follicle chain (B), and ovariole with abnormal egg chambers (B′), scale bars, 20 μm (A,B) and 100 μm (A’, B’). DAPI marks nuclei and Hts labels fusomes and cell membranes in panels A-B. Knockdown was induced in adults by shifting flies from 18 °C to 29 °C at eclosion, and ovaries were analyzed at day 7. **(C)** TF-specific *Drip* knockdown using two independent RNAi lines (*bab1-GAL4, tub-GAL80ts>Drip-IR1*; *Drip-IR2*) shows reduction in egg laying compared to control (*bab1-GAL4, tub-GAL80ts>+*). All data are mean ± SEM, N =23 independent experiments (each with 3 replicates) per genotype. **P < 0.01. **(D)** Reduction in number of eggs laid per day by control (*bab1-GAL4, tub-GAL80ts>+*) and TF-specific *GABA-B-R3* knockdown (*bab1-GAL4, tub-GAL80ts>GABA-B-R3-RNAi*). N=12, *P < 0.05. **(E)** Representative image of a germarium from *bab1-GAL4, tub-GAL80ts > GABA-B-R3-RNAi* females at day 5 after the temperature shift. Reduced cysts are observed in the germarium. Nuclei are labeled with DAPI, and Hts labels fusomes and cell membranes. Scale bar, 20 μm.

### SUPPLEMENTARY TABLES

Table S1.xslx Normalized gene expression

Normalized expression (mean +/- SD; N=3) of the indicated genes in S14 follicle cells (fc), early (e) d4-5 corpus luteum (CL), late (l) CL (d17-20), and mean (N=2) CL expression at 7AM/7PM on day 20.

Tabs show potentially important genes including all genes mentioned in the text grouped by:

<u>early:</u> genes likely to be involved prior to ovulation

<u>steroid:</u> genes involved in production and release of ecdysteroids, and other signals by the CL

<u>remodel:</u> genes potentially involved in remodeling fc into CL cells apoptosis: genes involved in Drosophila CL apoptosis, including many orthologs of genes involved in apoptosis of mammalian CL.

<u>neuropeptide:</u> Drosophila neuropeptide genes and their receptors

<u>CL late early:</u> genes with high expression in CL late / Cl early (Cl l / Cl e)

Table S2.xslx Normalized gene expression of all genes with non-zero expression in the Drosophila CL (alphabetical order by gene)

Normalized expression (mean +/- SD; N=3) of the indicated genes in S14 follicle cells (fc), early (e) d4-5 corpus luteum (CL), late (l) CL (d17-20), and mean (N=2) CL expression at 7AM/7PM on day 20.

